# Circadian oscillator interactions can generate multi-day behavioral rhythms

**DOI:** 10.64898/2026.12.03.771034

**Authors:** Vuong Hung Truong, Pishan Chang, Hugh David Piggins, Jihwan Myung

**Affiliations:** Laboratory of Braintime, Graduate Institute of Mind, Brain and Consciousness (GIMBC), Taipei Medical University, New Taipei City 235, Taiwan; School of Psychology and Neuroscience, University of Bristol, University Walk, Bristol, BS8 1TD, UK

**Keywords:** multi-day rhythms, infradian rhythms, suprachiasmatic nucleus, oscillator beating, phase slipping, saddle-node bifurcation, semilunar rhythm, geomagnetic activity

## Abstract

Behavioral rhythms that span days to weeks occur across mammals, but whether they follow lunar or geomagnetic cycles or arise within the circadian system remains unclear. We show that two coupled circadian oscillators of the suprachiasmatic nucleus (SCN) can generate such rhythms without a multi-day clock or an external cycle. Long-term locomotor recordings reveal multi-day rhythms in 54 of 75 mice (median period, 12.4 days), without a consistent relation to lunar phase or the geomagnetic field. In our model, coupling too weak to lock the dorsal and ventral SCN oscillators lets the faster one gain a full cycle on the other (a phase slip). Each slip takes one to two weeks over a wide coupling range in constant darkness, which can explain why these periods are common. Daily light confines the slips to a narrow coupling range, where they recur every 16 days, whereas two light intervals per day lock the oscillators at a large phase gap. PER2::LUC bioluminescence imaging of SCN explants from mice under this schedule shows that a larger dorsal-ventral phase gap accompanies more distinct activity bouts in the two dark intervals. These results indicate that phase slipping between circadian oscillators is sufficient to generate multi-day rhythms.

## Introduction

Biological timekeeping is not confined to the 24-h day. Across mammals, behavior and physiology also fluctuate over periods of several days to weeks. The suprachiasmatic nucleus (SCN) is the principal circadian (near 24-h) pacemaker that coordinates daily activity and rest. Bilateral SCN lesions abolish circadian locomotor and drinking rhythms in rodents^1^, and transplantation of SCN tissue into arrhythmic hosts restores rhythmicity with a period determined by the donor^2^. Yet long-term recordings also reveal multi-day fluctuations in wheel running, feeding, and drinking^3^. When circadian oscillators fail to fully synchronize, their interactions can produce slow, multi-day fluctuations in rhythm amplitude^4^. It remains unclear whether the multi-day rhythms of behavior track external environmental cycles or emerge intrinsically from interactions within the body’s timekeeping mechanisms.

Periods of about two weeks are particularly intriguing because they lie close to half of the 29.53-day synodic month. Such lunar and semilunar rhythms are well established in marine organisms, where moonlight, tides, and associated geophysical cues synchronize or entrain physiology and behavior^5,6^. Evidence in mammals has historically been mixed, and reports of lunar associations in human sleep conflict^7–9^. However, recent studies in mice have brought this question back into focus. Barde et al.^10^ observed fluctuations in spontaneous behavioral activity with periods near 14 and 28 days across nine cohorts housed in four independent facilities. These behavioral rhythms persisted in mice lacking the key circadian clock gene *Bmal1* in the forebrain, with activity peaking around the New and Full Moon. In addition, these behavioral fluctuations were associated with periodic geomagnetic variations, and in the ultradian range (periods shorter than 24 h) this association persisted in mice that lack the core clock genes *Cry1/2*. These findings suggest that solar and lunar cues shape mammalian activity partly independently of the canonical circadian clock. It remains to be tested if this alignment is reproduced elsewhere.

Similarity in period length alone cannot distinguish external synchronization from an internally generated rhythm. Establishing population-level semilunar entrainment requires more than a ∼14.77-day period; animals must also maintain a consistent phase relationship with the lunar or geophysical cycle across independent cohorts and recording windows. Conversely, when rhythms emerge intrinsically from circadian network interactions, their phase is set within each animal and can vary across individuals or experimental batches. This criterion matters most for relatively short recordings, in which a small number of cycles can produce apparently strong within-record phase relationships^6,11^. Here, infradian refers to periods longer than 24 h. Our analysis selects multi-day spectral peaks longer than 8 days without targeting 14 days. We use the descriptive interval of 10 to 17 days for approximately biweekly rhythms, and reserve semilunar for the environmental synchronization hypothesis.

An alternative source of multi-day rhythmicity lies in the coupling among circadian oscillators, which can generate slow beats. Depending on coupling strength, two oscillators with slightly different intrinsic periods will either lock into a fixed phase relationship (phase locking) or continuously drift past one another, a transition governed by a saddle-node bifurcation^12,13^. When coupling is weak relative to the intrinsic frequency mismatch, the faster oscillator repeatedly overtakes the slower one, gaining a full cycle each time (a phase slip). If both oscillators contribute to a common output, their summed signal alternates between constructive and destructive interference, peaking when they are in phase and diminishing when they are out of phase. This creates a slow amplitude envelope, the beat, with a period equal to the interval between successive phase slips. Importantly, this beat (or slip) period is determined by both the intrinsic frequency difference and the coupling strength between the oscillators. As coupling gets stronger, approaching the threshold where the oscillators lock together, their relative drift slows down. Consequently, two oscillators with periods near 24 h can generate a beat that lasts many days^4,14^. In this way, multi-day cycles can arise naturally from weak coupling and a small frequency mismatch, without requiring a dedicated multi-day oscillator.

The SCN provides the anatomical basis for these dynamics, as it functions as a network of heterogeneous, interacting circadian oscillators rather than a single, uniform clock. Specifically, dorsal and ventral populations of the SCN differ in their intrinsic timing, connectivity, and photic responsiveness. Vasoactive intestinal peptide (VIP)-rich ventral SCN oscillators drive the transmission of light information from the retina and can entrain dorsal regions during resynchronization, whereas arginine vasopressin (AVP)-rich dorsal populations shape the ensemble period and regional phase organization^15–22^. Recent work further emphasizes reciprocal interactions between VIP- and AVP-associated SCN populations rather than a purely hierarchical organization^23^.

The phase relationship between dorsal and ventral SCN subregions is highly plastic. Changes in daylength alter both regional phase separation and interregional coupling^24,25^, and extreme lighting regimes can force SCN oscillator populations apart by many hours^26–28^. One such regime is the light-dark-light-dark (LDLD) schedule, which divides each 24 h into two light intervals and two dark intervals of about 6 h each. Under LDLD or constant light, clock-gene expression becomes bimodal, and ventral and dorsal SCN regions can oscillate in antiphase^26–29^. This flexibility is important for a beating hypothesis, since sustained beating requires incomplete locking between the two oscillators.

Here we combined long-term behavioral recordings, mathematical modeling, and SCN imaging in explant culture to determine whether coupled circadian oscillators can intrinsically generate multi-day rhythms. We found multi-day rhythms with a median period of about 12 days under 12:12 light-dark (LD) cycles and in constant darkness (DD), without reproducible alignment to lunar or geomagnetic cycles across cohorts. A minimal model of dorsal (*D*) and ventral (*V*) SCN oscillators with asymmetric coupling generated such rhythms through slow phase slipping when coupling was too weak to overcome the intrinsic period mismatch. We further examined how light schedules and a hypothetical multi-day input modulate this slipping regime. Finally, PER2::LUC bioluminescence imaging of SCN explants linked *D-V* phase separation to the organization of daily activity. These findings show that phase slipping between circadian oscillators is a sufficient mechanism for multi-day behavioral rhythms.

## Results

### Multi-day behavioral rhythms in mice emerge without consistent lunar or geomagnetic associations

Long-term behavioral recordings revealed significant multi-day activity fluctuations under both LD and DD. To visualize these fluctuations across animals, we extracted daily circadian-amplitude estimates and aligned each recording to its fitted infradian maximum (Fig. 1a). The heatmaps show substantial variation in the timing, duration, and amplitude of multi-day fluctuations. We detected robust primary spectral peaks longer than 8 days in 28 of 41 LD mice (68%; Wilson 95% CI, 53–80%) and 26 of 34 DD mice (76%; 95% CI, 60–88%; Supplementary Table 2). Across these 54 mice, the median primary period was 12.36 days (IQR, 10.68–16.79 days).

**Figure 1.**
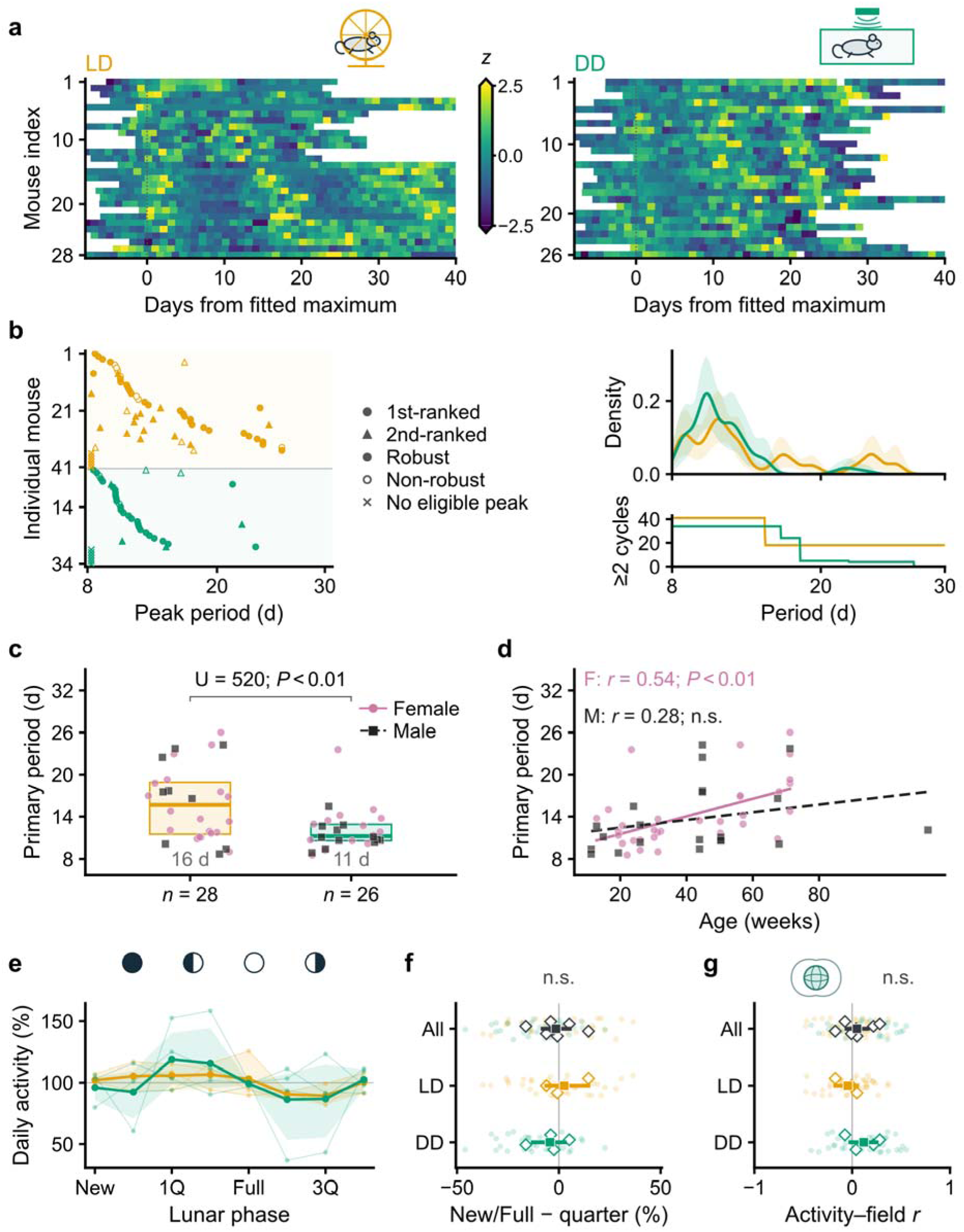
Multi-day behavioral rhythms in mice show heterogeneous periods without reproducible lunar or geomagnetic associations. **(a)** Phase-aligned daily circadian-amplitude fluctuations in 28 LD and 26 DD mice with robust primary infradian peaks. Rows represent mice; amplitudes are detrended, standardized and aligned to the fitted infradian maximum without rescaling time. White indicates missing data. Alignment does not independently establish recurrence. **(b)** Infradian spectral peaks across all 75 mice. Circles/triangles indicate first-/second-ranked eligible peaks; filled symbols satisfy the robust criterion (global false-alarm probability ≤0.05 and ≥2 observed cycles); open symbols indicate non-robust candidates. Crosses indicate no eligible peak. Adjacent density weights contributing mice equally; the lower strip counts recordings supporting ≥2 cycles at each period. **(c)** Robust primary periods, individual mice, medians and interquartile ranges (LD, 15.68 days, *n* = 28; DD, 11.22 days, *n* = 26; Mann-Whitney *U* = 520, *P* = 0.0071). **(d)** Associations between age and primary period by sex (females: *r* = 0.54, *n* = 33, *P* = 0.0011; males: *r* = 0.28, *n* = 21, *P* = 0.22). Age-by-sex interaction: *P* = 0.49. Pink circles/black squares indicate females/males in c, d. **(e)** Raw daily activity across eight astronomical lunar-phase bins, as a percentage of each mouse’s mean activity. Thin lines represent recording groups sharing calendar exposure; thicker lines show equally weighted group summaries. **(f)** New/Full-Moon versus quarter-Moon activity contrast, as a percentage of mean activity (pooled estimate, −1.4%; *P* = 0.87, BH *q* = 0.87). **(g)** Zero-lag correlations between raw daily activity and measured geomagnetic north-field residuals (pooled *r* = 0.049; *P* = 0.34, *q* = 0.87). Additional analyses: Supplementary Figs. 1 to 4 and Supplementary Tables 2, 3, 5, 6.

The period distribution was broad, with values clustering near 11 days and a tail extending toward longer periods (Fig. 1b). We evaluated up to two dominant spectral peaks per recording, identifying 88 candidate peaks across 75 mice. Seventy-two of these peaks were robust, with 18 mice exhibiting more than one robust peak (Supplementary Note 1). Additional analyses showed that a frequency detected in the first half of a long-term recording rarely recurred in the second half, and that rhythms aligned only partially across drinking, feeding, and wheel-running behaviors (Supplementary Figs. 1 and 2; Supplementary Table 3). This suggests that multi-day rhythms vary over time and across behavioral modalities.

The median primary period was longer under LD than DD (15.68 versus 11.22 days; Mann-Whitney *U* = 520, *n*_LD_ = 28, *n*_DD_ = 26, *P* = 0.0071; Cliff’s δ_DD−LD_ = −0.43; Fig. 1c). However, DD recordings were shorter, which limited their ability to capture longer periods (Fig. 1b; Supplementary Fig. 1a). To ensure a fair comparison, we restricted our analysis to periods between 8 and 15.47 days, the range in which every recording was long enough to contain at least two full cycles. When we compared each mouse’s most prominent significant peak within this window, the difference was no longer significant, with median periods of ∼12 days in LD and ∼11 days in DD (*U* = 350, *n* = 25 per condition, *P* = 0.44; Supplementary Fig. 1; Supplementary Table 2). Thus, the longer beating period under LD was partly due to unequal recording durations, and lighting condition was also confounded with recording site and behavioral modality.

Primary period was longer in older females (*r* = 0.54, *n* = 33, *P* = 0.0011), whereas the correlation in males was weaker and not statistically significant (*r* = 0.28, *n* = 21, *P* = 0.22; Fig. 1d). However, after adjusting for experimental condition, the age-by-sex interaction was not significant (*t*(49) = −0.70, *P* = 0.49), so the data give no clear evidence that the age dependence differs between the sexes (Supplementary Fig. 3; Supplementary Table 2).

We next investigated whether these multi-day fluctuations were associated with lunar or geomagnetic timing. Across all 75 mice, 3,231 complete recording days were available for direct comparisons with lunar phase and measured geomagnetic variation. Over the astronomical lunar cycle, raw daily activity near New and Full Moon was not consistently elevated relative to the first and last quarters (Fig. 1e), and the pooled New/Full-minus-quarter contrast was −1.4% of each mouse’s mean activity (95% whole-batch bootstrap interval, −7.9% to 5.3%; *P* = 0.87, *q* = 0.87; Fig. 1f). Similarly, no significant lunar phase difference was observed when LD and DD conditions were analyzed separately (Supplementary Table 5).

We then compared raw daily activity with the observed local geomagnetic north-field residual. The pooled zero-lag correlation was small (*r* = 0.049; 95% whole-batch bootstrap interval, −0.057 to 0.16; *P* = 0.34, *q* = 0.87; Fig. 1g). Because mice recorded simultaneously experienced the same lunar and geomagnetic conditions, we grouped them by calendar overlap rather than treating individual animals as statistically independent. For geomagnetic variation, merging overlapping recording windows within each site produced five groups and a pooled association near zero (*r* = 0.0050, permutation *P* = 0.92). For lunar phase, we merged overlapping recording windows regardless of site, which yielded four groups and a New/Full-Moon minus First/Last-Quarter activity contrast of −0.26% of each mouse’s mean daily activity (batch-rotation *P* = 0.95; Supplementary Table 5). Both associations remained near zero across all grouping schemes, as confirmed by the separate sensitivity analysis (Supplementary Fig. 4).

Complementary analyses testing whether activity clustered at specific phases of fixed semilunar or geomagnetic cycles revealed no significant alignment across 27 comparisons after multiple-testing correction (Supplementary Table 6). While weak, delayed, or nonlinear environmental effects cannot be ruled out, our recordings reveal diverse multi-day rhythms that lack a consistent preference for the New or Full Moon or a same-day association with geomagnetic fluctuations.

Together, these findings point toward an intrinsic biological origin within each animal.

### Frequency mismatch and coupling govern multi-day beating and phase locking

We next asked whether interactions between circadian oscillators can explain the multi-day timescales observed in mouse behavior. We constructed a minimal model of *D* and *V* SCN oscillatory populations with different intrinsic periods and asymmetric interactions, in which the input from *V* to *D* is repulsive and the input from *D* to *V* is attractive^24^ (Fig. 2a). Fitting the model parameters to the observed behavioral periods and to anterior SCN phase measurements (Methods) yielded intrinsic periods of 23.06 h for *D* and 25.93 h for *V* (Supplementary Table 1).

**Figure 2.**
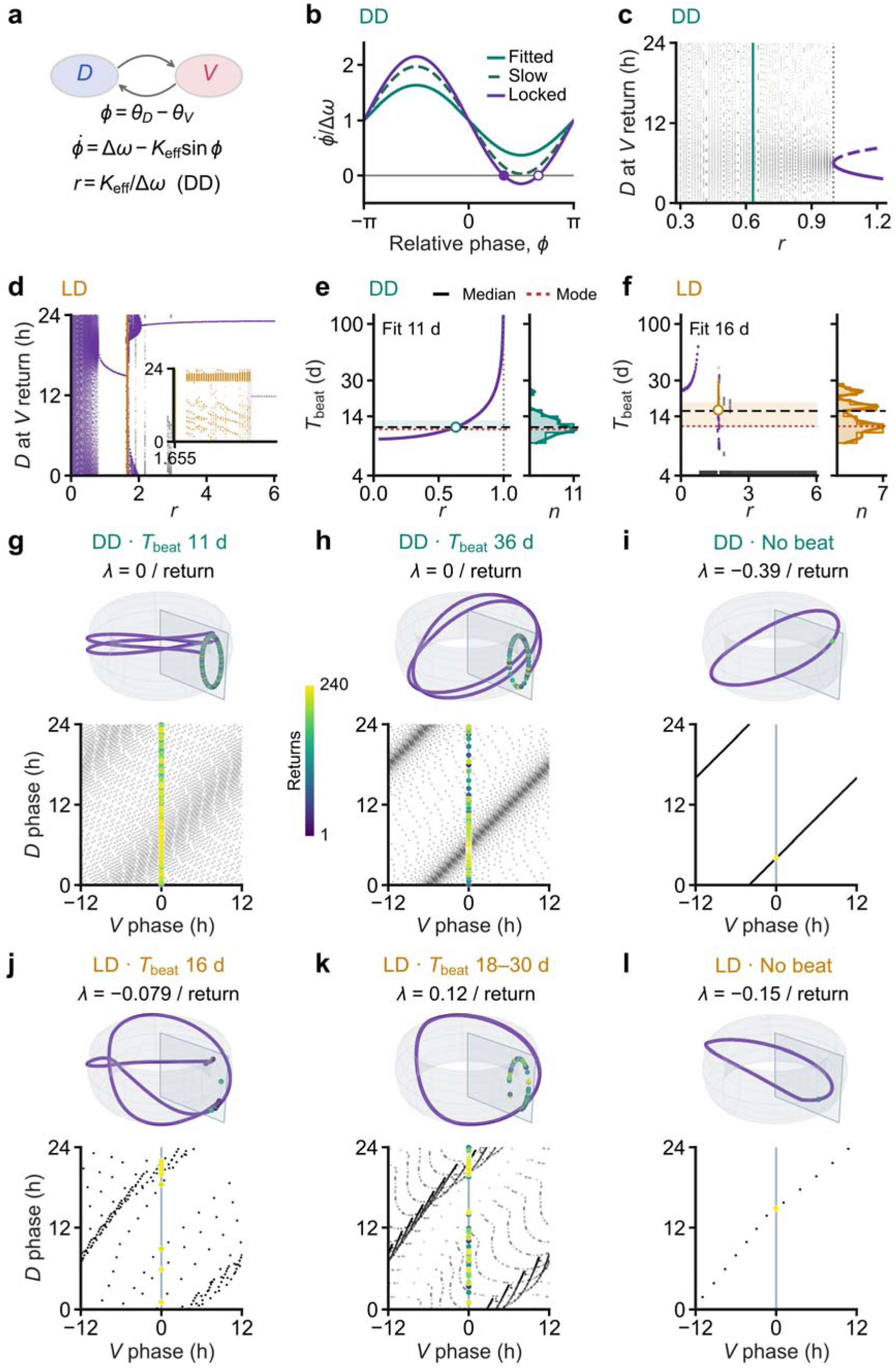
Circadian frequency mismatch and coupling govern the transition between multi-day beating and phase locking. **(a)** *D* and *V* SCN oscillators with attractive and repulsive interactions. Effective coupling is their difference; *r* is its ratio to intrinsic angular-frequency mismatch. **(b)** Normalized DD relative-phase speed for fitted (*r* = 0.632), slower-slipping (0.97), and locked (1.15) regimes. Positive speed throughout indicates slipping; filled/open circles mark stable/unstable fixed points. **(c)** *D* phase at *V*-cycle completions versus DD coupling ratio. Stable (solid) and unstable (dashed) branches emerge at *r* = 1. **(d)** LD return-phase diagram: purple/gray indicate fitted/alternative initial states; orange indicates local continuation, proportionally scaling couplings with frequencies and light-response parameters fixed. Inset: slipping (*r* = 1.65769) to daily locking (1.65789). **(e,f)** Analytical DD beat periods and numerical LD slip intervals alongside empirical robust-primary distributions (DD, *n* = 26; LD, *n* = 28). In f, colors follow d and ticks on the lower axis mark scanned ratios without sustained slips from the fitted initial state. Open circles identify fitted regimes; shading indicates empirical interquartile ranges; black dashed/red dotted lines mark medians/modes. **(g to l)** Joint *D-V* trajectories on a torus and two-dimensional phase portraits. Poincaré samples occur at forward *V*-phase-zero crossings. Purple curves span two return intervals; colored points show 240 successive returns. Black points sample intervening trajectories every 2 h. Opposite edges are equivalent. **(g to i)** DD fitted 11-day beating, slower 36-day beating, and a locked state; largest Lyapunov exponents are approximately 0, 0, and −0.39 per return. Slower/locked controls use total coupling 0.040 rad h ¹. **(j to l)** LD 16-day beating (*r* = 1.65469), irregular slips at intervals of 18 to 30 days (1.65769), and daily locking (1.65789); exponents are −0.079, 0.12, and −0.15 per return. The fitted trajectory repeats after 15 *V* returns and 16 light cycles, which completes one slip. Negative/positive exponents indicate convergence/divergence of nearby trajectories. Near-zero exponents with winding returns support quasiperiodic DD motion. Parameters: Supplementary Table 1; sensitivity and numerical checks: Supplementary Figs. 9 and 11.

In DD, beating depended on a balance between how different the natural speeds of *D* and *V* are (which drives them apart) and how strongly they are coupled (which pulls them together). The net pull, attraction minus repulsion, is the effective coupling. When this coupling is too weak to synchronize the *D* and *V* oscillators, the faster oscillator gains a full cycle on the slower one over many days; this repeated phase slipping creates a slow multi-day beat. For a given frequency mismatch, stronger coupling slows their relative drift and lengthens the beat period (Fig. 2b). Once the coupling-to-mismatch ratio (*r*) reaches 1, the system crosses a critical threshold (a saddle-node bifurcation) where a stable phase relationship becomes possible. Above this threshold, *D* and *V* lock at a fixed phase relationship and continue to oscillate without slipping past each other (Fig. 2c).

The time it takes for one oscillator to fully lap the other defines the beat period. Without coupling, *D* would lap *V* every 8.69 days based on their natural speed differences. Adding the fitted DD coupling (*r* = 0.632) slowed this drift and lengthened the beat period to 11.22 days, whereas pushing coupling closer to the locking threshold (*r* = 0.97) stretched the beat to ∼36 days (Fig. 2e). Below the locking threshold, the beat period stays roughly the same across most coupling strengths, jumping to much longer periods only right before the oscillators lock. This means the model does not need fine-tuning; a wide range of weak coupling strengths automatically produces rhythms of one to two weeks, matching our DD mouse recordings.

In LD, daily light adds a new layer of control, because each oscillator is also reset by light (Supplementary Fig. 6). The fitted LD model generated a 16.00-day beat, close to the observed LD median of 15.68 days (Fig. 2f), although its coupling-to-mismatch ratio (*r* = 1.66) lay above the DD locking threshold of 1. Because light periodically pushes both oscillators, increasing coupling no longer leads to a single permanent lock; instead, locked and slipping states alternate across different coupling strengths, and the outcome can even depend on the oscillators’ starting phases (Fig. 2d; Supplementary Fig. 9). As a result, predicting when the LD model beats or locks required direct computer simulations rather than the simple *r* = 1 rule used in DD.

To distinguish these states, we tracked the phase of *D* every time *V* completed one full cycle, a stroboscopic snapshot method known as a Poincaré section (Fig. 2g–l; under LD, we also tracked the phase of the light cycle). When the oscillators are locked, *D* returns to the same phase in every snapshot, whereas during phase slipping it shifts progressively from one snapshot to the next. We also measured the stability of each state using the largest Lyapunov exponent: negative values indicate a stable repeating state (nearby trajectories converge), near-zero values indicate smooth quasiperiodic drifting (trajectories wind continuously without converging or diverging), and positive values indicate chaos (nearby trajectories diverge exponentially). In the slipping DD cases, successive returns wound around the section without repeating exactly, and the largest exponent was near zero, as expected for a quasiperiodic beat (Fig. 2g,h). Stronger coupling produced a fixed return point and a negative exponent, indicating stable phase locking (Fig. 2i).

The fitted LD trajectory was periodic rather than quasiperiodic. Its complete state repeated every 16 days, with one *D-V* phase slip per recurrence, and small perturbations decayed toward this repeating pattern (Fig. 2j; Supplementary Fig. 11). A slight increase in both directed couplings while keeping their ratio fixed produced irregular slipping with intervals of 18 to 30 days and a positive Lyapunov exponent (Fig. 2k). This indicates sensitivity to small differences in initial phase, consistent with chaotic dynamics over the evaluated interval. Further strengthening of both couplings produced daily locking without sustained slipping (Fig. 2l).

The model thus shows how interactions between circadian oscillators can generate, prolong, or suppress multi-day beating. In DD, the balance between intrinsic frequency mismatch and effective coupling determines the transition from phase slipping to synchronization through a saddle-node bifurcation (Fig. 2c). Light input introduces more complex dynamics, with regular beating, irregular beating, or stable locking depending on coupling and initial phase relationships (Fig. 2d). These distinct dynamical regimes can explain why multi-day rhythms are detected in some mice but not others, and why their beat periods vary.

### Light schedules reshape beating dynamics and entrainment to multi-day external signals

We next examined how the modeled *D-V* rhythms appeared in activity and responded to slower external signals. The same fitted model, in which only the coupling differed between schedules, generated approximately 11-day beating in DD, repeating 16-day beating in LD, and daily locking with a large *D-V* separation under LDLD (Supplementary Table 1; Fig. 3a–c). The model has two outputs: simulated activity, which combines 80% *D* and 20% *V*, and the envelope, which is high when the two oscillators are in phase and low when they are apart.

**Figure 3.**
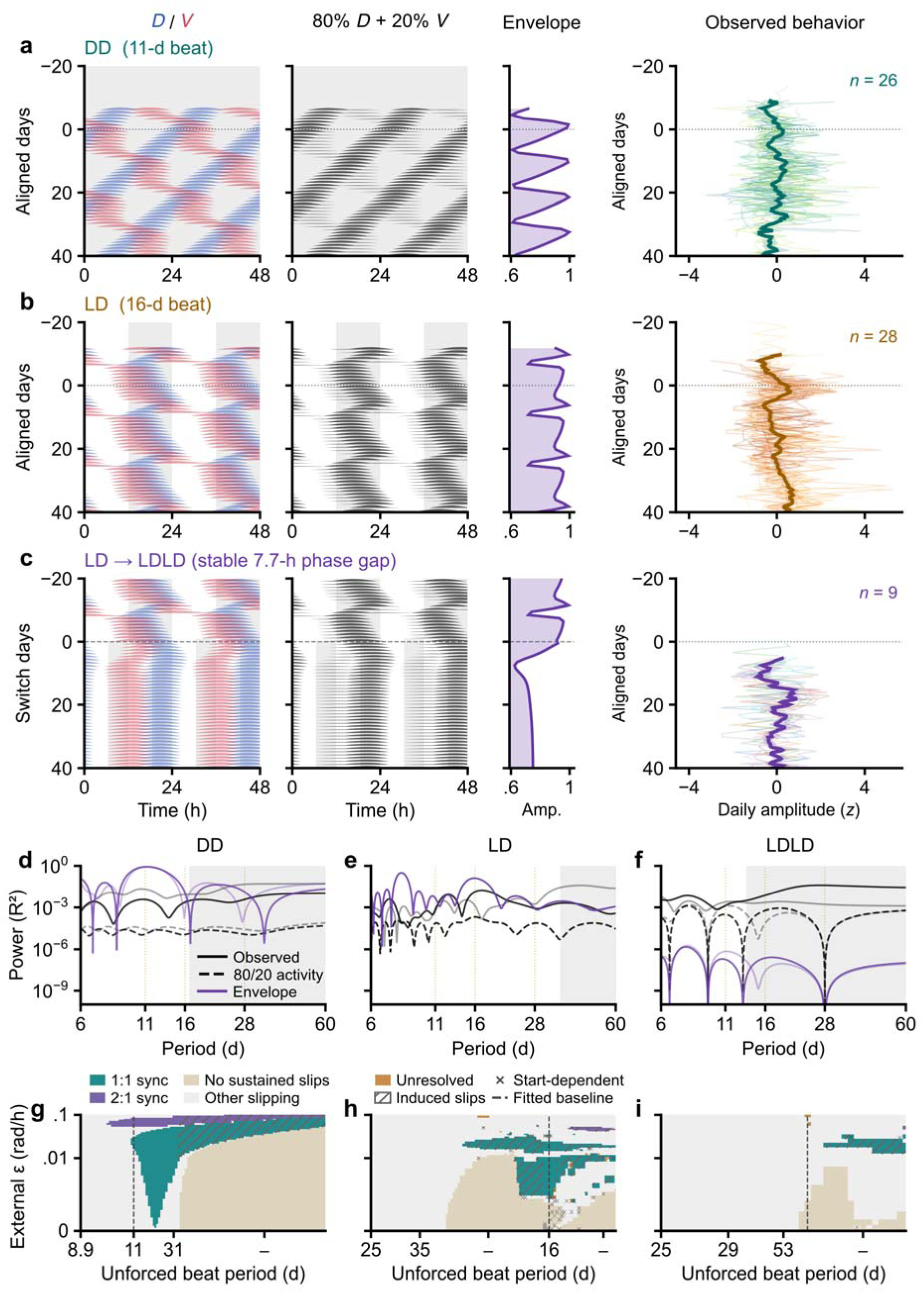
Light schedules reshape the simulated beat and its synchronization to a slow external input. **(a to c)** Simulated data under DD, LD, and LDLD, respectively. Columns show simulated *D* and *V* outputs, their rectified 80% *D* + 20% *V* activity mixture (black), daily mean phase-vector amplitude (the envelope; purple), and empirical behavior trajectories. Thin lines represent mice; thick lines and shading indicate means and SEM (DD, *n* = 26; LD, *n* = 28; LDLD, *n* = 9). Observed amplitudes were detrended and standardized within mouse for visualization only, not for raw-count spectral inference. DD/LD trajectories were aligned to independently fitted infradian maxima. LDLD model day zero marks the schedule switch; observed trajectories were translated together by 16.25 days to align their mean dip with the simulated transient. Experimental actograms and daily totals: Supplementary Fig. 14. **(d to f)** Lomb-Scargle spectra of two experimental examples per condition (solid black), simulated activity (dashed black), and the model envelope (purple), matched to recording duration and missing observations. Fainter lines indicate the second example. Spectral *R*² measures variance explained by a sinusoid, not physical amplitude agreement. Guides mark 11, 16, 28, and 60 days; gray indicates fewer than two cycles in at least one recording. **(g to i)** Synchronization maps for a 14.765294-day external input under DD, LD, and LDLD. The horizontal axis reports unforced beat period; spacing retains the coupling-ratio grid, so period labels are nonuniform and can be nonmonotonic under LD. A dash indicates no sustained unforced beat. The vertical axis gives input strength, ε (rad h ¹), with *D* input twice *V* input. Colors distinguish 1:1/2:1 synchronization (sync; one/two slips per external cycle), other slipping, no sustained slips, and unresolved responses. Dashed lines mark fitted coupling values; crosses indicate starting-phase dependence; hatching marks synchronized slips induced from nonbeating baselines. Parameters and diagnostics: Supplementary Table 1 and Supplementary Figs. 7 and 10.

The simulations are shown beside the aligned population daily activity amplitudes for visual comparison (Fig. 3a–c). For spectral comparisons, we chose two representative recordings per condition (Fig. 3d–f; Supplementary Fig. 14), with primary periods near 11 days in DD and periods near 17 and 15 days in LD, and with measured anterior SCN gaps of 7.3 and 7.1 h in LDLD.

The slow rhythm was clearer in the envelope than in simulated activity (Fig. 3d–f). In the first DD example, the spectrum of observed activity peaked near 11 days (*R*² = 0.0038, the fraction of variance explained at that period), whereas simulated activity was weaker and peaked near 7.2 days (*R*² = 2.9 × 10). In LD, the observed and simulated peaks were near 17 days (*R*² = 0.017) and 16 days (*R*² = 2.2 × 10). The LD envelope contained peaks near 8 and 16 days within the same repeating waveform, whereas under locked LDLD conditions, it had negligible multi-day power. On the daily scale, the LDLD envelope repeated every 12 h, while simulated activity remained predominantly 24-h periodic (Supplementary Fig. 10). Thus, relative phase between the two oscillators is expressed only weakly in the model’s locomotor output.

To test whether a slow external cycle can entrain these phase slips, we applied a hypothetical 14.77-day sinusoidal input (half the synodic month) acting twice as strongly on *D* as on *V*, and varied its strength alongside coupling. The resulting maps revealed regions of coupling and input strength in which phase slips synchronized to the external cycle (Arnold-tongue-like regions; Fig. 3g–i). A 1:1 response completed one *D-V* phase slip per external cycle, and a 2:1 response completed two, with both maintaining stable timing relative to the input.

In DD, these synchronization regions were broad (Fig. 3g), while in LD, synchronization could be lost and regained as the input strength increased (Fig. 3h). At the fitted coupling values, LD first synchronized at a lower input strength than DD, indicating that daily light did not uniformly suppress synchronization to multi-day signals. Because the fitted conditions also differed in coupling, we separately switched light on or off in the same LD-fitted oscillator pair. Without daily light, 1:1 synchronization first appeared at a higher input strength (0.035 versus 0.005 rad h ¹) but persisted over a broader range (Supplementary Fig. 7). Thus, daily light allows synchronization at lower input strengths, but over a narrower range.

Two routes to external synchronization occurred in DD and LD: capture of an existing beat, and induction of synchronized slips in an otherwise locked system (hatched areas in Fig. 3g–i). Under LDLD, all confirmed synchronized responses arose through the latter mechanism, and at the fitted LDLD coupling, stronger input induced slipping without 1:1 or 2:1 synchronization (Fig. 3i).

Although the input strength was not fitted to measured geomagnetic variation, these simulations demonstrate that a coupled SCN oscillator pair can, in principle, synchronize its phase slips to a multi-day external signal.

### Anterior SCN phase separation is associated with daily activity organization

Finally, we asked whether the *D-V* phase gap (the peak time of *D* minus that of *V*) was related to how mice split their activity between the two daily dark intervals under LDLD. To test this, we compared each mouse’s locomotor activity prior to tissue collection with ex vivo PER2::LUC bioluminescence imaging of its SCN explants. Our imaging dataset comprised 13 anterior-mid SCN (amSCN) and 12 posterior SCN (pSCN) regions (Supplementary Table 4). Within each region, micro-regions of interest (micro-ROIs) were grouped into two clusters using spectral clustering based on similarity between their PER2::LUC time series. The resulting clusters corresponded spatially to the dorsal (shell) and ventral (core) SCN (Fig. 4b).

**Figure 4.**
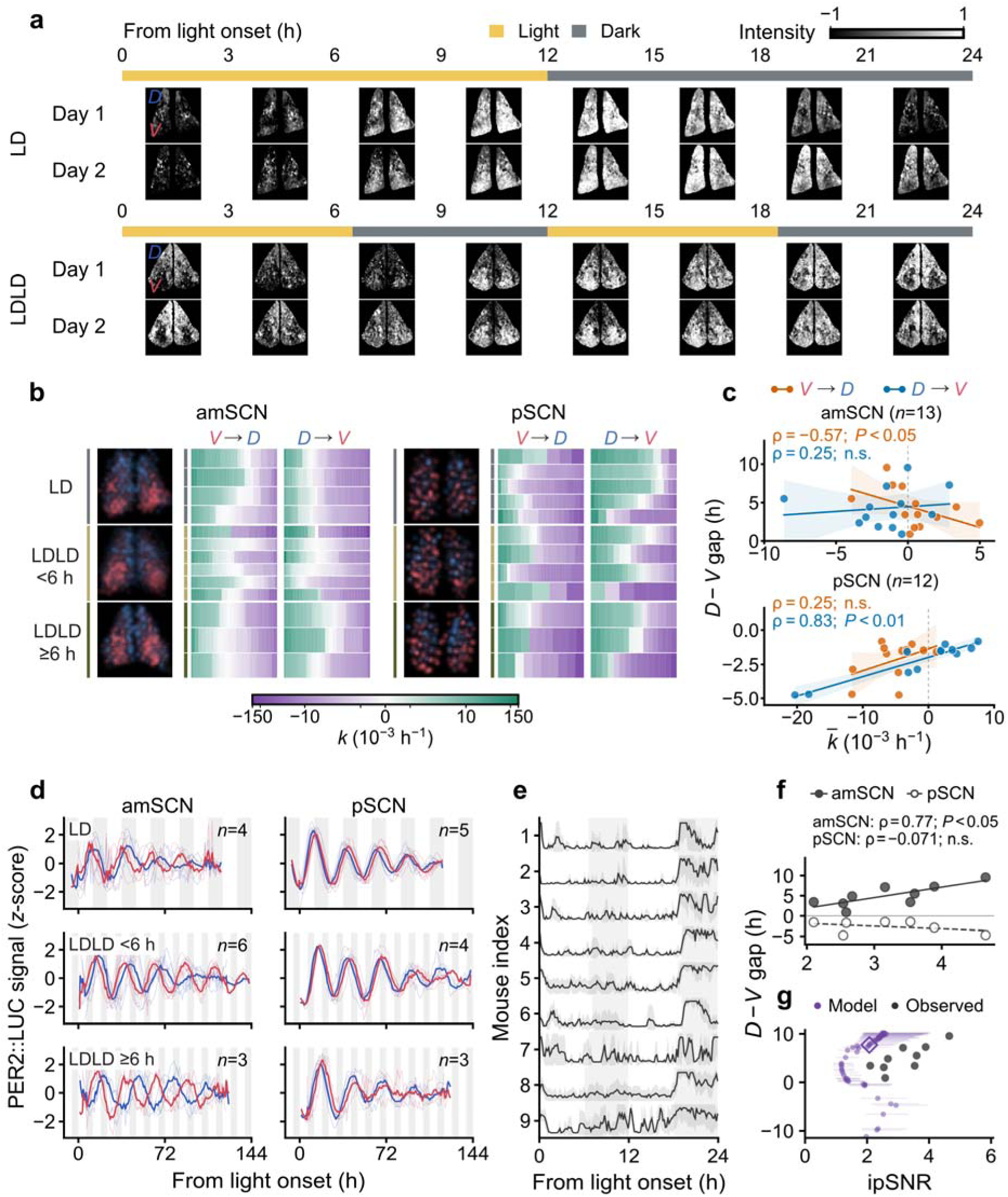
Anterior SCN phase gaps are associated with daily activity organization. **(a)** amSCN PER2::LUC images after LD and large-gap LDLD schedules. Three-hour averages span two days; pixels are scaled from −1 to +1 for each sample. Bars show the preceding light schedule. **(b)** Dorsal (*D*, blue) and ventral (*V*, red) micro-region-of-interest (micro-ROI) densities and ranked coupling heatmaps. Groups are LD, LDLD with an absolute anterior D−V gap <6 h, and LDLD with a gap ≥6 h (amSCN: 4/6/3 regions; posterior SCN [pSCN]: 5/4/3). Posterior grouping uses the same mouse’s anterior gap. Rows are ordered by decreasing signed regional gap within groups. Cells show each receiving ROI’s mean coupling from opposite-cluster senders, including zeros, ranked by coefficient. Teal and purple indicate phase attraction and repulsion, respectively. **(c)** Signed *D−V* gap (positive when *D* peaks later) versus mean *V*→*D* (orange) or *D*→*V* (blue) coupling across LD and LDLD (amSCN, *n* = 13; pSCN, *n* = 12). Lines and bands show linear fits and pointwise 95% confidence intervals for fitted means. Only posterior *D*→*V* survived four-test Benjamini-Hochberg correction (Spearman ρ = 0.83, *P* = 0.0016, *q* = 0.0066; two-sided test, 200,000 mouse-label permutations). Panel annotations give uncorrected *P* values. More attractive or less repulsive coupling accompanied smaller gaps. **(d)** Standardized regional PER2::LUC trajectories (thin) and equal-region means (thick); gray indicates projected darkness. **(e)** Display-scaled activity profiles from the final seven days before explantation (nine LDLD mice, numbered by decreasing inter-peak signal-to-noise ratio [ipSNR]); envelopes show across-day standard deviations and background shading indicates darkness. **(f)** Signed gap versus behavioral ipSNR. Filled points/solid line: amSCN (ρ = 0.77, *n* = 9, *P* = 0.021, *q* = 0.043); open points/dashed line: pSCN (ρ = −0.071, *n* = 7, *P* = *q* = 0.91). Exact two-sided mouse-label permutation tests were corrected across regions. **(g)** Gap versus ipSNR as in f, for observed amSCN values (gray) and the model (purple) across 62 LDLD coupling settings. Purple points and horizontal bars show medians and central 95% count-variability intervals from 300 seven-day gamma-Poisson simulations per setting; the diamond marks the fitted model. Individual networks: Supplementary Figs. 12 and 13.

Images and regional traces revealed pronounced phase gaps between *D* and *V* amSCN rhythms in a subset of LDLD samples. The representative LD recording showed closely timed *D* and *V* peaks, while the large-gap LDLD example retained visibly separated peaks across successive days (Fig. 4a,d). Gaps of at least 6 h occurred in three of the nine LDLD amSCN regions but in none of the 12 pSCN regions across both schedules, with median absolute gaps of 3.4 h in the amSCN and 1.5 h in the pSCN. Phase gaps did not differ significantly between LD and LDLD in either region (both *P* = *q* = 0.11; Supplementary Table 4). However, *D* peaked later than *V* in the amSCN and earlier in the pSCN. In the paired comparison, the signed *D*−*V* phase gap was 5.0 h greater in the amSCN than in the pSCN (*n* = 11 pairs, Wilcoxon *W* = 0, *P* = 9.8 × 10).

We next compared these phase gaps with each mouse’s locomotor activity during the final week before tissue collection (6–7 days per mouse; Fig. 4e). To quantify how distinctly mice split their activity into two daily bouts, we calculated the inter-peak signal-to-noise ratio (ipSNR), which measures how prominently the activity peaks in the two dark intervals stand out above the day-to-day variability between them. Mice with larger anterior *D-V* phase gaps had higher ipSNR (Spearman ρ = 0.77, *n* = 9, exact permutation *P* = 0.021, two-region BH *q* = 0.043; Fig. 4f; Supplementary Table 4). This positive relationship held when single mice were excluded one at a time (ρ = 0.67–0.88), whereas the posterior association was not significant (ρ = −0.071, *n* = 7, *P* = *q* = 0.91). Because we defined ipSNR after inspecting this dataset, and an alternative contrast metric did not replicate the effect, this finding should be interpreted as exploratory.

We then asked which interactions between *D* and *V* accompany a large phase gap. From the phases of 1,705 micro-ROIs in 14 mice, we estimated directed coupling from dorsal to ventral (*D*→*V*) and ventral to dorsal (*V*→*D*) micro-ROIs (Fig. 4b; Supplementary Figs. 12 and 13), where positive coupling pulls the receiver toward the sender’s phase (attraction) and negative coupling pushes it away (repulsion)^24^. With the two schedules pooled, the pSCN with more attractive or less repulsive *D*→*V* coupling had *D* and *V* peaks closer together (Spearman ρ = 0.83, *n* = 12, permutation *P* = 0.0016, BH *q* = 0.0066; Fig. 4c). In the amSCN, regions with lower *V*→*D* coupling tended to have larger gaps, but this was not significant after correction for multiple comparisons (ρ = −0.57, *n* = 13, *P* = 0.047, *q* = 0.094). In a separate exploratory analysis of the nine LDLD mice (1,136 fitted micro-ROIs), mice with lower *V*→*D* coupling in the amSCN had higher ipSNR (ρ = −0.90, *n* = 9, exact permutation *P* = 0.0020, BH *q* = 0.016). This suggests that more distinct daily activity bouts accompany weaker attraction or stronger repulsion from *V* to *D*.

We then tested whether changing coupling in the model could reproduce this relationship between regional timing and daily activity. The fitted model produced anterior phase gaps of 2.9 h under LD and 7.7 h under LDLD, compared to fitting targets of 2.1 and 7.3 h (Supplementary Table 1; Supplementary Fig. 5). To generate a range of phase gaps, we varied effective LDLD coupling across 62 settings while holding the remaining parameters fixed. To represent variability in behavioral counts, a gamma-Poisson observation model added random fluctuations to the simulated activity output. We estimated its count scale and dispersion from the activity levels and day-to-day variability of the nine mice, without using their SCN phase-gap labels or fitting the gap-ipSNR correlation. Noise altered the recorded output, not the underlying oscillator dynamics.

Across the 62 coupling settings, larger simulated *D-V* phase gaps were associated with higher median ipSNR (ρ = 0.58; Fig. 4g), that is, with more distinct activity bouts in the two dark intervals. Repeating the 7-day simulations 300 times per setting yielded a median correlation of ρ = 0.43 (central 95% simulation range, 0.29–0.55), and this positive relationship held when we halved or doubled the day-to-day activity variability. Thus, while the model underestimated the absolute ipSNR values seen in the nine mice (mean absolute error, 1.7 units; Supplementary Note 1), it reproduced the positive link between phase gap size and ipSNR. Together, these findings connect anterior SCN phase organization to how mice partition activity across the two daily dark intervals under LDLD. Because these phase gaps were measured ex vivo, future work will be needed to test whether dorsal and ventral SCN oscillators undergo repeated phase slips in vivo.

## Discussion

We sought to determine where multi-day behavioral rhythms originate, and we find that they require neither a slow oscillator nor an external cycle. The unilateral SCN comprises ∼10,000 oscillators, and the synchronization of this network has traditionally been viewed as reducing phase dispersion and strengthening robustness in rhythmicity. With a unimodal frequency distribution, synchronization follows a monotonic path described by a supercritical pitchfork bifurcation^30^. However, the SCN is composed of heterogeneous subpopulations, most notably the dorsal and ventral (shell and core) groups considered in this work. Its synchronization behavior approximates two-oscillator dynamics, and the onset of synchronization occurs via a saddle-node bifurcation^31^. Even without a clear bimodal period distribution, the corresponding skewed frequency distribution can be approximated by two underlying components^32^.

Beating-like amplitude modulation in the infradian range can arise naturally from two coupled circadian oscillators. Under DD, their relative phase has exactly two states, locked and slipping, separated by a saddle-node bifurcation, and close to the bifurcation the slipping becomes arbitrarily slow. Consistent with this, the long-term locomotor activity records showed the signatures of multi-day rhythms (54 of 75 mice), and their periods were distributed with a right skew and a tail toward long periods. This is the pattern expected from two-oscillator populations spread over a range of coupling strengths, because the slip period stayed near 10 to 15 days over most of the unlocked range and lengthened only close to the bifurcation boundary (i.e., where the multi-day modulation disappears). Periods of 10–15 days are therefore the generic outcome of loose coupling of the SCN network organization. Related mechanisms have long been recognized in nonlocally coupled oscillator networks, where breathing or nonstationary chimera states generate collective modulation on timescales longer than the period of the constituent oscillators^33,34^. A recent circadian application of this framework likewise showed emergent multi-day rhythms in a ring network^35^. Our model differs in its biologically motivated, asymmetric *D*-*V* coupling^24^ and in its explicit transition between phase slipping and synchronization, with beat period determined by intrinsic frequency mismatch and effective coupling. This endogenous mechanism does not exclude environmental modulation. Although we did not find strong evidence for multi-day entrainment, the semilunar tracking reported in forebrain-specific *Bmal1* knockout mice has been interpreted as evidence for an SCN-independent mechanism^10^. However, the original study that provided the data reported residual, low-amplitude SCN PER2::LUC oscillations^36^.

Light-dark cycles can support a more complex multi-day organization of locomotor activity than constant darkness. Although light entrains the dominant circadian component to 24 h, the amplitude of locomotor activity can modulate over longer timescales. In our model, periodic light input makes the dynamics depend on each oscillator’s phase relative to the light cycle, which expands the range of behavior available to the coupled system. Physiologically, the SCN coordinates a distributed network of local clocks that can respond to multiple entrainment cues^37^. For example, light can stimulate corticosterone release through the SCN pathway^38^, while insulin and IGF-1 relay feeding time to cellular clocks^39^. An analogous consequence is the scalloping of activity during the estrous cycle, timed jointly by SCN-controlled hypothalamic clocks and gonadotropin-entrained gonadal local clocks^40^, which is not discernible in C57BL/6 female mice under DD^41^.

A limitation of many long-term recordings, particularly those involving clock-gene mutations and knockouts, is that they encompass too few multi-day cycles. Although these records allow us to assess apparent phase alignment with environmental cues, their duration makes it difficult to establish persistent periodicity or distinguish endogenous rhythmicity from environmental influences. Future work could address this limitation with longer historical recordings of raw locomotor activity from open repositories, in which individual records are analyzed by a common method.

In this study, we used ipSNR to quantify the reproducibility of two daily activity bouts, which have historically been interpreted in terms of morning (*M*) and evening (*E*) oscillators^14^. Although two-bout organization is less distinct in C57BL/6 mice than in Syrian hamsters, long photoperiod (daylength) recordings often show two separated activity bouts not observed under short photoperiod, which corresponds to the wider *D-V* phase gap in SCN explants previously entrained to a long photoperiod^24^. Our LDLD paradigm provided a more direct test of the relationship between SCN phase organization and behavioral bout structure by imposing two dark intervals within a 24-h day, each of which draws an activity bout when entrainment succeeds. We found that larger amSCN *D-V* phase gaps were associated with more reproducible two-bout activity patterns during the final week of entrainment. However, the neural mechanisms linking regional SCN phase organization to these behavioral components remain to be established.

The two-oscillator model contains two coupling degrees of freedom, which represent attractive and repulsive interactions. Reduced effective coupling can therefore arise from weaker attraction, stronger repulsion, or a combination of both, which makes a specific mechanism difficult to identify from phase separation alone. Our exploratory estimates provide two distinct directional clues. In the pooled LD and LDLD imaging analysis, higher signed posterior *D*→*V* coefficients were associated with less negative *D*−*V* phase gaps. This is consistent with more attractive or less repulsive coupling accompanying closer alignment of dorsal and ventral peak times. In a separate analysis restricted to LDLD mice, clearer behavioral bouts were associated with lower signed anterior *V*→*D* coefficients in the primary fit, consistent with less attractive or more repulsive effective phase interactions. This association was sensitive to the fitting window and regularization choices. The signed ROI-level coefficients describe effective interactions between local phase trajectories and are not direct estimates of the two aggregate coupling magnitudes in the model.

Previous reports of photoperiod-dependent SCN coupling^24^ and age-related SCN desynchronization^42^ provide biological context for changes in oscillator coordination, but do not establish which coupling component, if any, is altered under LDLD. Distinguishing these alternatives will require targeted perturbation alongside simultaneous measurements of dorsal and ventral phases and behavior.

Beyond the mouse SCN, multi-day rhythms recur in human physiology, in mood rhythms^43^ and in seizure timing^44^, and the question often is whether a multi-day cycle requires a multi-day process. Our model shows that it does not. Two coupled circadian oscillators near the loss of phase locking can generate slow temporal structures whose period is sensitive to changes in coupling and intrinsic frequency mismatch. Within this framework, weaker effective coupling or greater intrinsic period differences can favor phase slipping, so that multi-day modulation emerges from circadian dynamics.

Because SCN coupling and phase organization are plastic and change with light cycles, seasonal daylength, and aging, multi-day behavioral rhythms could serve as a non-invasive readout of the stability of the circadian network. While the exact circuit pathways linking SCN subregional dynamics to behavioral timing remain to be mapped, this framework motivates the use of longitudinal activity tracking to look for disrupted circadian coupling in conditions such as seasonal affective disorder, mood disorders, shift work, and age-related circadian decline.

## Methods

### Animals and behavioral datasets

Long-term behavioral recordings were obtained from independent cohorts at the University of Bristol and Taipei Medical University. The Bristol LD cohort comprised 41 PER2::LUC mice^45^ on a C57BL/6J background (25 females and 16 males; midpoint age 78.5–498.5 days) maintained under 12:12-h light-dark conditions. PhenoMaster recordings provided matched 10-min measurements of drinking, feeding, and wheel running for each mouse in their original instrument units. The Taipei DD cohort comprised 34 *Foxj1*-Cre^+/−^;*Bmal1*^flx/flx^;PER2::LUC mice on a C57BL/6J background (17 females and 17 males; midpoint age 90–790 days) monitored using LocoBox^46^. Before transfer to constant darkness, mice were entrained to 12:12-h LD with light from 07:00 to 19:00 (150–200 lux). The *Foxj1*-Cre allele is the tamoxifen-inducible *Foxj1*^CreERT^^2::GFP^ knock-in^47^. None of the *Foxj1*-Cre mice received tamoxifen by either dietary administration or injection; thus, tamoxifen-dependent Cre recombination was not experimentally induced during these recordings.

Animal experiments at Taipei Medical University were approved by its Institutional Animal Care and Use Committee (IACUC protocols: SHLAC2023-0039 and SHLAC2023-0076). Experiments at the University of Bristol complied with the United Kingdom Animals (Scientific Procedures) Act 1986, were conducted under a UK Home Office Project Licence, and were approved by the University’s Animal Welfare and Ethical Review Body (ASU289). Animal research is reported in accordance with the ARRIVE guidelines developed by the National Centre for the Replacement, Refinement and Reduction of Animals in Research (NC3Rs).

### Behavioral spectral analysis and statistical testing

The two datasets were homogenized by summing DD activity acquired at 1-min resolution into non-overlapping 10-min bins. Infradian structure was quantified using Lomb-Scargle periodograms implemented in Astropy 7.2.2, with a floating mean, standard normalization, and 30 samples per peak. The analysis did not target a 14-day period. For each recording, the eligible period range extended from >8 days to the smaller of 30 days or half of the available recording duration, which ensured that every candidate represented at least two observed cycles. Behavioral spectral inputs were not log-transformed, standardized, smoothed or detrended; standard periodogram normalization refers to power, not a transformation of the counts.

Interior spectral maxima were retained when their prominence was at least 7.5% of the dominant power within the eligible range. Statistical significance was assessed using the global Baluev false-alarm probability over the complete eligible frequency range. The highest-prominence significant maximum was designated the robust primary peak. All significant eligible maxima were retained for analyses of multiple peaks and harmonic structure. If no eligible peak was significant, the highest-prominence candidate was flagged as a fallback and excluded from robust-primary comparisons. The Fig. 1b power-ranking display is distinct from primary selection by prominence.

To prevent animals with several significant peaks from contributing disproportionately to the population distribution, peak-density estimates were weighted so that each mouse contributed equal total weight. Population modes were estimated from this equal-mouse distribution, with uncertainty assessed using 5,000 equal-mouse bootstrap resamples. Primary-period uncertainty within individual mice was assessed using 300 moving-block bootstrap resamples. Relative infradian power was calculated as integrated 10–17-day power divided by integrated power over the record-specific eligible range with the upper bound shortened when required by recording duration. The same spectral procedure was applied independently to drinking, feeding, and wheel-running records.

Because the longest detectable period depended on recording duration, period-specific support was defined as the number of recordings for which the half-duration upper bound included a given candidate period. As a sensitivity analysis, LD and DD comparisons were repeated over the common 8–15.47-day interval that was searchable in every recording. Peaks kept the significance assigned over the full eligible range, which is conservative for this narrower interval, so false-alarm probabilities were not recalculated.

### Phase-aligned daily amplitude display

For each complete local day (144 unique finite 10-min bins), counts were fitted to an intercept plus 24-h sine and cosine terms; daily amplitude was the square root of the sum of their squared coefficients. One straight-line trend was subtracted per mouse, and residuals were divided by their population SD. The phase of a sinusoid at the unchanged primary period supplied a constant horizontal shift. The display included 2,529 complete mouse-days from the same 54 robust-primary records.

### Multiple peaks and held-out recurrence

For mice containing at least two significant infradian peaks, harmonic organization was assessed from the shorter and longer periods within each mouse. Their deviation from a 2:1 relationship was compared with a null distribution generated by 10,000 between-mouse reassignments, thereby testing whether harmonic pairing was stronger within animals than expected from the population period distribution alone.

Temporal recurrence was tested using a held-out fixed-frequency analysis rather than independently detecting peaks in both halves of each recording. Eligible recordings were divided into two equal segments, each containing at least 18 complete days. A significant 8 to 17-day frequency was selected using only the first half and then tested, without re-estimating its frequency, in the second half. Second-half explanatory power was quantified as harmonic partial *R*² relative to an intercept-only model. Significance was determined from 5,000 within-record permutations of contiguous 3-day blocks, with Benjamini-Hochberg correction across first-half-positive mice. At the population level, the mean second-half partial *R*² across these mice was compared with the corresponding block-permutation null (Supplementary Fig. 1; Supplementary Table 3).

### Behavioral comparisons, age, and sex

Robust primary periods were compared between LD and DD using a two-sided Mann-Whitney test with Cliff’s δ as an effect-size estimate. Because lighting condition was confounded with recording site, genotype, sensor modality, and recording-duration distribution, this comparison was treated as an observational cohort contrast rather than an isolated effect of lighting. The common-support 8–15.47-day analysis was used to assess sensitivity to differences in detectable period range.

Within the Bristol cohort, robust primary periods were compared across drinking, feeding, and wheel-running with the Friedman test (Supplementary Fig. 2; Supplementary Table 3). Pairwise period correspondence was evaluated using Spearman correlation and paired Wilcoxon tests.

Age associations were first described separately within females and males using Pearson correlations. Formal sex differences in age dependence were then tested using ordinary least-squares models containing lighting condition, sex, age, and the age-by-sex interaction. Within the

Bristol LD cohort, modality-specific models included sex, age expressed per 10 weeks, and age-by-sex. The interaction term tested whether the age slope differed between females and males; significance within one sex and non-significance within the other was not interpreted as evidence of a sex difference unless the interaction itself was supported.

### Two-oscillator *D*-*V* model

*D* and *V* SCN subregions were represented as phase oscillators with angular frequencies ω_D_ and ω_V_:

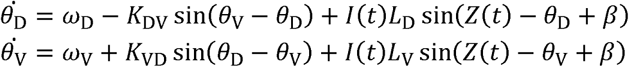

Here *K*_DV_ > 0 is the magnitude of repulsive *V*-to-*D* coupling and *K*_VD_ > 0 attractive *D*-to-*V* coupling. The light phase was *Z(t)=2πt/24*, with *I(t)=1* during light on and 0 during light off. DD is constant darkness, 12:12 LD used light from zeitgeber time (ZT) 0 to 12, and LDLD used two daily light bouts. The oscillators shared one phase-response offset β but had different light-response amplitudes *L*_D_ and *L*_V_.

Coupling terms were parameterized by *K_Ʃ_=K_VD_ + K_DV_* and *K_eff_=K_VD_ − K_DV_*. In DD, with *ϕ* = *θ*_D_ – *θ*_V_ and Δ*ω* = *ω*_D_ – *ω*_V_, *ϕ̇* = Δ*ω* – *K*_eff_ sin *ϕ*.

For the positive branch, the locking parameter *r* = *K*_eff_/Δω < 1 gives rise to a beat, whereas *r* = 1 defines the saddle-node locking boundary. The beat period is

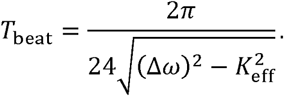

### Model parameter optimization

Model parameters were fitted to summary measurements rather than individual activity trajectories. Targets included the DD and LD infradian periods, anterior SCN *D-V* phase gaps under LD and bifurcated LDLD, and the corresponding *D* and *V* peak times. Posterior SCN measurements, behavioral ipSNR, environmental alignment, infradian power, and age and sex effects were not used for fitting.

We searched eight parameters describing the intrinsic frequency difference, coupling strengths, and responses to light. The mean intrinsic frequency and total DD coupling were held fixed, and effective DD coupling was constrained analytically by the observed DD beat period. Latin-hypercube sampling explored both a broad parameter range and neighborhoods around three predefined starting points. Promising candidates were then refined numerically. Gradient-based refinement did not converge successfully; the selected improvement came from bounded Powell optimization, which does not require gradients.

The leading candidates were checked with 500 settling days followed by 720 simulation days, with 5-min integration steps. The best candidate meeting the specified criteria reduced the fitting error by 6.3%, from 5.2195 to 4.8927. It reproduced the constrained DD beat period of 11.217 days and an LD beat period of 16.000 days, compared with the observed LD median of 15.684 days. Predicted *D-V* gaps were 2.90 h under LD and 7.70 h under LDLD, compared with observed targets of 2.10 and 7.27 h. Agreement with absolute peak times remained approximate.

The fitting score measures agreement with the calibration targets; it is not a statistical test, and parameter confidence intervals were not estimated. Search settings, target weights, and numerical checks are provided in the Supplementary Methods, with selected parameters in Supplementary Table 1.

### Poincaré section on the torus and dynamical classification

Because both θ*_D_* and θ*_V_* are angular variables, each is defined modulo 2π. The joint *D-V* state therefore lies on a torus: one circular direction represents *D* phase and the other *V* phase. A continuous trajectory on this torus describes how the two oscillator phases evolve relative to one another over time. Rather than analyzing the full continuous trajectory directly, we constructed a Poincaré section by sampling the system whenever *V* completed a forward cycle, θ*_V_* = 2π*k*. At each such crossing, *V* is at the same phase, so the return map records how *D*, and in LD also the phase of the daily light cycle, have changed from one *V* cycle to the next. In DD, movement of successive section points around the cut indicates continued relative-phase winding, whereas repeated return to the same point or finite set of points indicates periodic recurrence or phase locking. Under LD, the daily light phase must also be retained because the *D-V* projection alone does not represent the full forced-system state. Fig. 2 shows 240 consecutive section returns together with the corresponding continuous trajectories on the torus.

Mean relative winding was estimated from the slope of the unwrapped phase difference (θ*_D_* − θ*_V_*)/(2π). Successive completed 2π crossings of this relative phase defined individual beat intervals. The winding rate, recurrence, and stability were evaluated separately, because a trajectory can wind regularly, wind irregularly, or remain phase locked. Local stability of the return dynamics was quantified using Lyapunov exponents of the Poincaré map. The Jacobian of the return map was estimated numerically by applying small perturbations to the section state and measuring how these perturbations changed at the next return. Repeated multiplication by Jacobians can make one perturbation vector grow or shrink exponentially and can cause numerical overflow or collapse onto a single direction. We therefore used *QR* renormalization: after each return, the evolving perturbation vectors were decomposed into an orthogonal matrix *Q* and an upper-triangular matrix *R*. The vectors in *Q* were used as normalized directions for the next step, while the logarithms of the diagonal elements of *R* accumulated the local expansion or contraction rates. Their long-run averages give the Lyapunov exponents.

Negative exponents indicate local attraction of nearby section trajectories, values near zero are consistent with neutral or weakly stable motion, and positive exponents indicate local sensitivity to initial conditions, consistent with chaotic dynamics. Initial-state sensitivity was assessed using the fitted initial condition, one alternate start, and a 4 × 4 grid of *D-V* starting phases.

### Model activity readout and spectral comparison

For display and behavioral comparison, the model output was

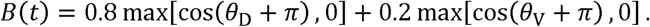

The corresponding weighted phase-vector amplitude was

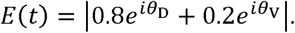

*E(t)*, called the envelope in the Results, measures the modeled degree of *D-V* phase alignment and is unchanged when the sign of the phase difference is reversed. Fig. 3a–c compares model trajectories with aligned population trajectories of daily activity amplitude. Fig. 3d–f compares model spectra with those of two representative mice per condition. Model spectra were evaluated on the corresponding elapsed recording windows, without individual parameter fitting.

### SCN imaging and *D*-*V* organization analysis

SCN imaging included 15 PER2::LUC reporter mice (11 males and 4 females): 12 control mice and three *Vip*-Cre^+/−^;*Bmal1*^flx/flx^ mice carrying the reporter. Five mice were maintained under conventional 12:12 LD and 10 under LDLD. Conventional LD consisted of light from 07:00 to 19:00. Before 8 June 2026, LDLD consisted of light from 00:30 to 07:00 and from 12:30 to 19:00; thereafter, light occurred from 01:00 to 08:00 and from 13:00 to 20:00. PER2::LUC bioluminescence images were acquired hourly.

After exclusion of F2654 for poor signal quality, the PER2::LUC analysis included 14 mice (11 males and 3 females): five LD mice and nine LDLD mice. Ages at SCN collection ranged from 8 to 42 weeks. Region-specific quality control yielded 13 anterior and 12 posterior SCN regions (M2968 anterior and M2771 posterior regions were excluded, and no posterior region was recorded for M2831). Control and *Vip*-Cre^+/−^;*Bmal1*^flx/flx^ samples were pooled for primary analyses, with genotype-stratified sensitivity analyses reported separately. No statistically significant genotype differences were detected, although the small *Vip*-Cre^+/−^;*Bmal1*^flx/flx^ subgroup limited inference (Supplementary Fig. 8; Supplementary Table 4).

Three bioluminescence imaging setups (IMG1 to IMG3) operated in parallel. All used an Olympus UPlanApo 10×/0.40 NA objective combined with a reducing relay optic to increase photon collection by optical telecompression, according to the principle described previously for long-term circadian tissue imaging^48^. IMG1 and IMG2 used an Olympus U-TV0.35XC-2 relay with a Hamamatsu ORCA-R2 camera, which gave a nominal effective magnification of 3.5×. IMG3 used a Leica 0.5× relay with a Hamamatsu ORCA-R2 camera, which gave a nominal effective magnification of 5.0×. Hand-drawn ImageJ masks defined left and right amSCN and pSCN regions. Fixed micro-ROIs were 3×3 pixels for IMG1/IMG2 and 4×4 pixels for IMG3. Compact bright artifacts were identified frame-by-frame and replaced by local median values. Background was estimated outside dilated SCN masks and harmonized using a prescan noise scale. The first 12 frames were discarded, and up to five subsequent days were analyzed. No temporal smoothing was applied. Slow baseline variation was removed using adaptive Hodrick-Prescott detrending. Candidate cutoffs of 42, 48, 60, 72, 84, 96, and 120 h were evaluated for each sample, and the cutoff minimizing residual baseline drift while preserving circadian power was selected.

Micro-ROI circadian rhythms were characterized using Lomb-Scargle analysis over 20 to 28 h. Pairwise similarity was calculated from partial correlations after controlling for the slice-wide population mean, and normalized spectral clustering^49^ with the number of clusters fixed at *k* = 2 identified two spatial populations. Images were anatomically oriented and affinely registered before cluster assignment. The two clusters were labeled Dorsal and Ventral solely from their registered anatomical positions and were never reordered according to phase. Acrophase was estimated from detrended, unsmoothed traces. Signed *D*−*V* phase differences were calculated circularly, with positive values indicating *D* later than *V*. An absolute phase difference of at least 6 h defined the descriptive large-gap phenotype.

### Matched LDLD behavior and inter-peak SNR

Imaging animals were matched to retrospective behavior recorded 7 days immediately before explantation. Two dark-bout activity maxima were identified from the two dark phases. Inter-peak signal-to-noise ratio (ipSNR) was defined as the mean height of the two maxima divided by the RMS day-to-day variability between them. Associations with signed *D−V* gaps were tested using permutations and BH correction across anterior and posterior regions.

For model comparison, all oscillator parameters were held fixed except *K*_eff_, which took 62 values. Each setting generated a *D-V* gap and a simulated seven-day behavioral profile. A shared gamma-Poisson observation model was used to convert deterministic model activity into count-like observations. The overdispersion parameter α was estimated from the empirical mean-variance relationship of the matched behavioral profiles, under the assumption Var(*Y*) = μ + αμ^2^. For each mouse, α was estimated from all 144 daily phase bins as the excess variance above the Poisson expectation, and the median estimate across mice was used for all simulations. Neither model parameters nor observation noise were fitted to the ipSNR-gap correlation.

### Directed coupling inference from SCN phases

We fitted a first-harmonic Kuramoto model to PER2::LUC micro-ROIs labeled anatomically as *D* or *V*, according to the phase-coupling approach used previously for the SCN^24^. The analysis included 1,705 micro-ROIs from 13 amSCN and 12 pSCN regions across 14 mice. Phases were interpolated between supported peaks in detrended traces. For each region, a continuous 72-hour window was selected to retain the largest number of complete ROI trajectories, with at least two ROIs per cluster. The earliest window was selected in the event of a tie. Phase gap and behavioral ipSNR were not used for window selection. Phase velocities were estimated by centered differences on the audited hourly grid, which yielded 71 observations from 73 phase samples per ROI. Phase velocities were regressed on sine differences between sender and receiver phases, with an unpenalized receiver-specific frequency intercept and no self-coupling.

*L1* regularization (LASSO) selected sparse coefficient sets^50^. The primary analysis used shuffled ten-fold cross-validation and the one-standard-error rule to select the penalty, with centering and scaling performed within training folds. Sensitivity analyses used contiguous validation folds, the minimum-error penalty, and independently selected 60-hour windows. Cross-validation was used for penalty selection rather than independent assessment of predictive performance. Coefficients were returned to their physical scale (h ¹), and regional means included all fitted cross-cluster coefficients in each direction, including zeros. Positive and negative coefficients indicate phase attraction and repulsion, respectively, in the fitted model. These signed ROI-level estimates are distinct from the aggregate coupling magnitudes of the two-oscillator model. Spearman associations with signed *D*−*V* acrophase gap were assessed across pooled LD and LDLD samples using 200,000 mouse-label permutations, with two-sided *P* values and Benjamini-Hochberg correction across four region-by-direction comparisons (Fig. 4c). The pooled tests were not adjusted for lighting schedule. Exact two-sided Spearman mouse-label permutation tests assessed the separate LDLD-only associations with signed acrophase gap and behavioral ipSNR, with correction across eight comparisons. The two regional gap-ipSNR tests in Fig. 4f formed a separate correction family. Fig. 4b shows ranked mean coupling to each receiving ROI. Supplementary Figs. 12 and 13 show up to 12 nonzero cross-cluster coefficients per direction and sample, selected by absolute magnitude for display.

### Lunar and geomagnetic association analyses

Astropy 7.2.2 with the built-in ephemeris supplied geocentric synodic lunar phase at local noon, with Europe/London or Asia/Taipei dates and Bristol daylight-saving changes. Phase zero denoted New Moon and π Full Moon. Four fixed 90° sectors were centered on New Moon, First Quarter, Full Moon and Last Quarter. For each mouse, the mean of the New/Full sector means minus the mean of the quarter-sector means was divided by its overall native daily mean and multiplied by 100. This defines a comparable relative effect, not a transformed input trajectory; native-count contrasts were also retained. Every sector had at least one date for every mouse under every sampled rotation. Eight fixed 45° bins were used only to display the phase-folded profile. Unlike reconstructed-waveform peak tests, this contrast directly tests the New/Full activity preference reported by Barde et al.^10^.

Bristol field observations were from Hartland (HAD), obtained through the British Geological Survey World Data Centre; Taipei observations were from Neicheng (NCG), approximately 36 km from Taipei Medical University, obtained through Taiwan’s Central Weather Administration. NCG one-second/minute IAGA-2002 observations were averaged to UTC hours. ChaosMagPy 0.16 with CHAOS-8.6 estimated the core field through spherical-harmonic degree 20 and static field through degree 185. The modeled geodetic north field was subtracted from observed X. Residuals were averaged by local day, and at least 20 valid hours were required. The direct test used this actual daily residual, not a fitted 14.77- or 27.28-day component.

For each mouse, we calculated the zero-lag Pearson correlation of raw daily counts with the date-matched residual. Fisher *z* values were averaged first across mice within each timing batch and then equally across batches; tanh of the latter mean is the reported *r*. The lunar contrast used the same equal-mouse/equal-batch weighting. There were seven original timing batches (three Bristol LD, four Taipei DD). For 10,000 null draws, lunar phases received a common uniform circular rotation within each batch. Magnetic values received a common integer-day circular shift of the full contiguous batch calendar, followed by each mouse’s unchanged observed-date mask. Missing behavioral dates therefore did not compress elapsed time. Two-sided *P* was (1 + number of absolute null statistics at least as large as observed)/10,001. Six primary tests (two endpoints in each of All, LD and DD) formed one BH family. Percentile intervals used 5,000 whole-batch bootstrap resamples (seed 20261014).

Sensitivity analyses grouped overlapping recording windows either within each site (five groups) or across both sites (four groups). Multiple-testing correction was applied separately to the six within-site tests and four available cross-site tests. In the cross-site analysis, incomplete Neicheng geomagnetic coverage prevented pooled and DD significance tests; missing measurements were not filled in. Because few independent groups were available, bootstrap intervals were treated as descriptive measures of uncertainty. The time-shift tests assume that alternative timing alignments provide a reasonable comparison, but long-term trends and joining the end of a record to its beginning may affect the results. Additional checks examined lags of up to seven days, rank correlations, sex differences, and omission of individual batches; these were exploratory and were not used to select significant findings. Complete analysis settings and statistics are provided in Supplementary Table 5.

Complementary analyses of periodicity and phase alignment, including the 27 corrected comparisons, are reported in Supplementary Table 6. Consumption analyses are reported separately in Supplementary Fig. 2 and Supplementary Table 3. The periodicity and phase-alignment analyses tested whether raw activity counts followed astronomical phase or geomagnetic components with periods of 14.765294 and 27.2753 days, while the timing of peak activity was allowed to vary freely. Consequently, a good fit indicates that activity contains a compatible rhythm, not that it aligns with a particular lunar phase or independently tracks the measured geomagnetic field. The direct analyses did not require re-estimating behavioral phase or refitting model parameters.

### Environmental susceptibility model

To test whether a slow external cycle could influence *D-V* phase slipping, the fitted oscillator pair was extended with an independent 14.765294-day sinusoidal input. *D* received +2ε sin ψ and *V* received +ε sin ψ, so the *D-V* phase difference received a net +ε sin ψ drive. The 2:1 sensitivity ratio is a phenomenological assumption rather than a measured transduction mechanism, and ε is expressed in rad h^−1^, not in geomagnetic units. No conversion from measured nT to neural forcing strength was assumed.

DD, LD and LDLD susceptibility maps used the same external period but their condition-specific fitted coupling regimes. Both directed couplings were scaled proportionally when *r* = *K*_eff_/Δω was varied, which preserved their attractive-to-repulsive ratio. Separate categories distinguished 1:1 synchronization, 2:1 synchronization, other slipping, no sustained slips, unresolved states, and slips induced by forcing from baselines that did not beat without it. Only the separate matched light-only control holds the oscillator parameters fixed while removing daily light (Supplementary Fig. 7).

### Use of AI-assisted tools

OpenAI Codex was used to assist with refactoring, code organization, file management, documentation, and reproducibility checks. It was not used to formulate the study hypotheses, define the statistical analysis strategy, select biological interpretations, or make inferential decisions. All analytical methods, model assumptions, statistical procedures, and scientific interpretations were determined and reviewed by the authors. AI-assisted code changes and outputs were inspected and validated before use.

## Data availability

Source behavioral recordings and SCN imaging data, acquisition timestamps, anatomical ROIs, and linked animal and recording metadata have been deposited in a private OSF project (https://osf.io/e5jvc/), which will be made public upon acceptance. Behavioral recordings include wheel-running, drinking, feeding, and passive-infrared activity. Third-party Hartland geomagnetic observations (https://wdc.bgs.ac.uk/) and the CHAOS-8.6 field model (https://doi.org/10.5281/zenodo.20668319) are not redistributed and can be obtained from their original providers (see repository documentation). Historical Neicheng geomagnetic observations require authorized access through the Taiwan Central Weather Administration (https://gdms.cwa.gov.tw/) and are not redistributed because redistribution permission has not been established.

## Code availability

Analysis and figure-generation code, installation instructions, figure outputs, and numerical result tables have been deposited in GitHub (https://github.com/vuonghtruong/multi-day-beating-rhythms). The reproduction workflow starts from the deposited source data; environmental analyses additionally require the separately obtained Hartland and Neicheng records and the CHAOS-8.6 field model.

## Acknowledgements

This work was supported by the National Science and Technology Council, Taiwan (112-2314-B-038-063, 113-2314-B-038-121 and 114-2320-B-038-052-MY3; J.M.), the Higher Education Sprout Project of the Ministry of Education, Taiwan (DP2-TMU-114-N-06; J.M.), and the Biotechnology and Biological Sciences Research Council, UK (BB/R019223/1, BB/W000865/1 and BB/Z517458/1; H.D.P. and P.C.).

## Author contributions

V.H.T. and P.C. contributed equally to this work. V.H.T. contributed to the constant-darkness data, carried out the analyses and modeling, prepared the figures, and wrote the original draft. J.M. contributed to the original draft, revised the manuscript, secured funding, and supervised the study. P.C. and H.D.P. contributed to the light-dark data and revised the manuscript.

## Competing interests

The authors declare no competing interests.

## Notes

### Competing Interest Statement

The authors have declared no competing interest.

