## Supplementary Information for "Circadian oscillator interactions can generate multi-day behavioral rhythms"


Vuong Hung Truong [1,†], Pishan Chang [2,†], Hugh David Piggins [2], Jihwan Myung [1,*]

[†] These authors contributed equally: Vuong Hung Truong, Pishan Chang.

* Correspondence: Jihwan Myung, jihwan@tmu.edu.tw


#### Supplementary Note 1. Supplementary Results

##### Individual variability and recurrence of multi-day rhythms

Multiple robust spectral peaks were detected in 18 mice. The selected shorter-longer period pairs were closer to a 2:1 relationship than expected after between-mouse reassignment (median harmonic deviation = 0.17; permutation $P = 0.0092$), although only 28% fell within the specified 1.90 to 2.10 ratio (Supplementary Fig. 1; Supplementary Table 3). This indicates partial harmonic organization without establishing a fixed pair of behavioral rhythms.

Evidence for recurrence at a constant frequency was limited. Seven of 42 sufficiently long records contained a significant first-half peak suitable for testing. Only one corresponding second-half result was nominally significant, and none survived false-discovery-rate correction. The aggregate held-out test was also unsupported ($P = 0.18$; Supplementary Fig. 1).

Robust primary periods were detected in 10 of 41 drinking records and 12 of 41 feeding records, both with medians near 15 days. Among ten mice with robust peaks in all three modalities, periods did not differ significantly (Friedman $\chi^2(2) = 2.9$, $P = 0.23$). Wheel-running and drinking periods were positively correlated (Spearman $\rho = 0.65$, $P = 0.041$), whereas the other modality associations were unsupported (Supplementary Fig. 2; Supplementary Table 3).

Relative 10 to 17-day behavioral power decreased with age among females ($r = -0.41$, $n = 42$, $P = 0.0074$), whereas the association in males was weaker and unsupported ($r = -0.16$, $n = 33$, $P = 0.37$). The age-by-sex interaction was not significant ($P = 0.28$; Supplementary Fig. 3; Supplementary Table 2), providing no evidence of different age-related slopes between sexes.

##### Environmental sensitivity and shared recording histories

Auxiliary fixed-period analyses found occasional apparent lunar or geomagnetic alignment in individual recordings, but no significant phase concentration after correction across the 27 environmental comparisons (minimum $q = 0.14$; Supplementary Table 6). In Taipei, a nominal mouse-level association with the 14.77-day magnetic reference ($P = 0.043$) weakened under recording-batch rotation ($P = 0.14$) and further grouping of overlapping recording histories ($P = 0.36$). These comparisons illustrate the sensitivity of environmental phase statistics to shared calendar exposure.

The complementary harmonic analyses used freely fitted behavioral phases at fixed frequencies. Their explanatory power therefore measures compatibility with a periodic timescale rather than an independent association with the measured magnetic waveform. Descriptive correlations at fixed lags from −7 to +7 days did not establish a corrected delayed association (Supplementary Fig. 4; Supplementary Table 5). The limited number of independent recording histories remains an important constraint on environmental inference.

##### Stability and behavioral expression of simulated rhythms

The light-response amplitudes selected during calibration differed substantially between model populations. Ventral light gain was approximately 150 times dorsal gain, although the normalized response functions had the same phase dependence (Supplementary Fig. 6). This asymmetry is a model parameter, not an independent measurement of regional light sensitivity.

The LD coupling scans revealed coexistence of periodic beating and daily phase locking, together with sensitivity to initial conditions (Supplementary Fig. 9). Near the local transition, phase-slip intervals became irregular and finite-time return-map exponents remained positive under step-size checks. No complete recurrence was detected over the evaluated 64-return window. The corresponding locked state showed contraction of small perturbations (Supplementary Fig. 11). These findings establish local numerical sensitivity but do not independently prove asymptotic chaos.

The fitted phase dynamics produced multi-day recurrence more clearly than the specified behavioral readout. In the 720-day DD model evaluation, the strongest eligible activity peak had $R^2 = 7.5 \times 10^{-8}$, compared with a median empirical peak of 0.0049. Under LD, modeled activity had $R^2 = 0.00026$ near 16 days, compared with an empirical median of 0.0067 (Supplementary Fig. 5). The corresponding phase-vector envelope retained substantially stronger slow structure.

Daily spectral organization also differed between model output and experimental activity. Under LDLD, the model phase-vector amplitude was strongly 12-h-periodic, whereas the weighted activity output was predominantly 24-h-periodic. The empirical exemplar showed comparatively greater 12-h structure (Supplementary Fig. 10). Thus, regional oscillator separation did not automatically reproduce the temporal organization of locomotor activity.

#### External forcing and SCN-behavior sensitivity

The identical-parameter light control showed that the effect of a slow external input depended on daily illumination. With the fitted LD oscillator parameters held constant, the unforced light-off system was phase locked. On the sampled control grid, 1:1 synchronized slipping first appeared at $\varepsilon = 0.035$ rad $h^{-1}$ without daily light, compared with 0.005 rad $h^{-1}$ with light (Supplementary Fig. 7). The light-off response therefore represented induction of slipping rather than synchronization of an existing beat.

Synchronization of the modeled phase difference did not always generate appreciable activity modulation. Across the fitted-DD 1:1 conditions, the imposed-period activity amplitude was only 0.0017 to 0.036% of mean daily activity. These responses describe hypothetical oscillator forcing and cannot be converted directly into effects of measured geomagnetic fields.

The SCN-behavior observation model showed a similar distinction between qualitative and quantitative agreement. In the secondary comparison conditioned on each measured anterior SCN gap, the model reproduced a positive ordering of predicted ipSNR values (Spearman $\rho = 0.88$ for observed gaps versus median predictions). Independent count realizations gave a median correlation of 0.70 and a central 95% simulation range of 0.33 to 0.92. Nevertheless, the mean absolute ipSNR error was 1.7 units, and none of the nine observed values fell within its corresponding simulation interval. The modeled relationship was therefore directionally consistent with the observations but underestimated their absolute scale.

### Supplementary Methods

#### Numerical validation of phase slipping and locking

Model dynamics were evaluated independently of parameter optimization. Relative phase slipping was quantified from the unwrapped *D-V* phase difference, with one completed slip defined as a net gain of one cycle by one oscillator relative to the other. Temporary reversals did not count as additional slips. To distinguish sustained slipping from phase locking, we examined relative-phase progression, recurrence, and local stability separately.

Poincaré sections were constructed at forward completions of the *V* oscillator cycle. Under LD, the full return state included both *D* phase and the phase of the daily light cycle. Recurrence was assessed over up to 64 successive returns, requiring circular errors below 0.001 rad. Lyapunov exponents were calculated from numerically perturbed trajectories using QR renormalization, with 300 settling and 3,000 evaluated returns. Reliability was checked by halving the integration step from 5 to 2.5 min and reducing the perturbation magnitude tenfold. Inconsistent classifications remained unresolved rather than being assigned to slipping or locking states.

The dependence on initial conditions was examined using the fitted starting phases, an alternative starting state, and a 4 × 4 grid of initial phase combinations. Coupling sensitivities scaled both directed coupling magnitudes proportionally, preserving their relative contributions. These calculations characterize the model's possible long-term states rather than their prevalence in animals (Supplementary Figs. 9, 11).

#### Model-empirical data comparison and external synchronization

For comparisons with experimental activity, the fitted model was evaluated at each selected mouse's original recording duration, timestamps, and missing-data positions. No parameters or phases were fitted to individual behavioral trajectories. The activity output and phase-vector amplitude were analyzed separately. The latter measures the alignment of the two modeled oscillators and is not an envelope extracted from measured locomotor activity.

A complementary time-frequency analysis examined circadian structure over periods of 5 to 40 h (Supplementary Fig. 10). Four-day windows were advanced every 12 h, and sinusoidal fits were calculated from the original signal values. Windows required at least 80% data coverage. Spectral power was expressed as the fraction of variance explained by a sinusoid within each window, using a common scale across modeled and observed signals. No smoothing, detrending, or normalization of the input trajectories was applied.

For the external synchronization analysis, an imposed 14.765294-day sinusoidal input acted on the *D* and *V* oscillators with relative amplitudes of 2:1. DD and LD maps sampled 107 coupling ratios and 47 input strengths, whereas LDLD used 42 ratios and 17 strengths. Each condition was simulated from two starting states, with 600 settling days followed by two consecutive 1,200-day evaluation windows.

Synchronization required one or two completed relative-phase slips per external cycle, at least 20 completed slips, negligible long-term drift relative to the imposed cycle, and bounded variation in the relative phase over both evaluation windows. A spectral peak at the imposed period alone did not constitute synchronization. Forced trajectories were compared with their corresponding unforced states to distinguish synchronization of existing beating from forcing-induced phase slipping. Numerical disagreements were classified as unresolved.

To isolate the effect of daily illumination, an additional control used identical intrinsic frequencies, coupling strengths, and external input while removing or restoring the daily light signal

(Supplementary Fig. 7). The imposed input was not calibrated to measured geomagnetic amplitudes.

#### SCN quality control and behavioral observation-model sensitivity

Regional SCN analyses retained anatomically assigned dorsal and ventral populations after quality control. Sample F2654 was excluded because of poor signal quality, while M2968 anterior SCN and M2771 posterior SCN were excluded because of irregular or noisy regional signals. Companion regions meeting quality criteria were retained. No posterior region was recorded for M2831.

For the two-cycle image sequences, registered pixel intensities underwent the sample-specific preprocessing already used for the regional analysis. Each pixel was rescaled using one fixed transformation across the displayed 48-h sequence. This visualization preserves the relative timing of intensity changes but not absolute differences in luminescence amplitude between pixels. It does not represent independently segmented single cells.

Behavioral inter-peak signal-to-noise ratio (ipSNR) was calculated from the final seven calendar days before explantation, excluding collection and designated cage-change dates. The numerator was the mean height of activity maxima identified within the two dark intervals. The denominator was the root-mean-square day-to-day standard deviation between these maxima, excluding 0.5 h adjacent to each. Intervening bins were included regardless of illumination. Exact mouse-label permutations assessed correlations with SCN phase gaps, with Benjamini-Hochberg correction across the two regions.

For model comparison, LDLD effective coupling was varied across 62 settings while total coupling and all remaining fitted parameters were held fixed. A shared gain of 522.4200 counts per model unit converted deterministic activity into expected behavioral counts. Independent gamma-Poisson observations were generated with variance $\mu + \alpha\mu^2$, where $\mu$ is the expected count and dispersion $\alpha = 0.537227$ was estimated from the empirical day-to-day mean-variance relationship. Neither parameter was fitted to the observed SCN-gap-ipSNR correlation.

At each coupling setting, 300 independent seven-day count records were generated and analyzed using the empirical ipSNR procedure. Sensitivity analyses halved or doubled the dispersion and used both historical LDLD light-bout durations. A secondary comparison selected the nearest simulated setting for each observed anterior SCN gap without fitting to its behavioral ipSNR. Simulation intervals therefore describe variation under the specified observation model rather than confidence intervals for biological parameters.

### Supplementary tables and figures

#### Supplementary Table 1. Optimized *D-V* model parameters.

| Parameter | DD | LD | LDLD |
| --- | --- | --- | --- |
| $D$ intrinsic period $\tau_D$ (h) | 23.063715 | 23.063715 | 23.063715 |
| $V$ intrinsic period $\tau_V$ (h) | 25.930166 | 25.930166 | 25.930166 |
| $D$ angular frequency $\omega_D$ (rad $h^{-1}$) | 0.272427286 | 0.272427286 | 0.272427286 |
| $V$ angular frequency $\omega_V$ (rad $h^{-1}$) | 0.242311801 | 0.242311801 | 0.242311801 |
| Frequency mismatch $\Delta\omega$ (rad $h^{-1}$) | 0.0301154850 | 0.0301154850 | 0.0301154850 |
| Repulsive $V$ to $D$ magnitude $K_{DV}$ (rad $h^{-1}$) | 0.0033589049 | 0.022895733 | 0.011633116 |
| Attractive $D$ to $V$ magnitude $K_{VD}$ (rad $h^{-1}$) | 0.022391095 | 0.072727604 | 0.053683424 |
| Coupling sum $K_{\Sigma}$ (rad $h^{-1}$) | 0.025750000 | 0.095623337 | 0.065316540 |
| Effective coupling $K_{\mathrm{eff}}$ (rad $h^{-1}$) | 0.019032190 | 0.049831872 | 0.042050309 |
| Relative coupling $r$ | 0.63197356 | 1.6546927 | 1.3963019 |
| $D$ light gain $L_D$ (rad $h^{-1}$) | Inactive[1] | 0.0010633547 | 0.0010633547 |
| $V$ light gain $L_V$ (rad $h^{-1}$) | Inactive[1] | 0.15787639 | 0.15787639 |
| Common light response phase $\beta$ (rad) | Inactive[1] | 0.70347236 | 0.70347236 |
| Daily light intervals (h from onset) | None | 0 to 12 | 0 to 6.5 and 12 to 18.5 |

Couplings are positive magnitudes: $D$ receives $-K_{DV} \sin(\theta_V - \theta_D)$, and $V$ receives $+K_{VD} \sin(\theta_D - \theta_V)$. $K_{\mathrm{eff}} = K_{VD} - K_{DV}$; $K_{\Sigma} = K_{VD} + K_{DV}$; $r = K_{\mathrm{eff}}/\Delta\omega$. [1]Light input is absent in DD. Mean intrinsic frequency and DD total coupling were fixed; the DD beat constrained effective coupling. Other parameters were optimized. Intrinsic periods are model estimates, not cellular measurements; parameter confidence intervals were not estimated. Simulations retain full precision and use an 80% $D$ + 20% $V$ activity readout. See Supplementary Methods and Supplementary Fig. 5 for fitting and numerical checks.

**Supplementary Table 2. Behavioral infradian rhythms and demographic associations.**

| Analysis / group | $n$ | Estimate | SE / interval | Statistic | df | $P$ | BH $q$ |
|---|---|---|---|---|---|---|---|
| **Robust peak prevalence; Wilson 95% intervals (%)** | | | | | | | |
| LD · Any >8-d peak | 28/41 | 68% | 53 to 80 | — | — | — | — |
| LD · 10 to 17-d component | 23/41 | 56% | 41 to 70 | — | — | — | — |
| DD · Any >8-d peak | 26/34 | 76% | 60 to 88 | — | — | — | — |
| DD · 10 to 17-d component | 22/34 | 65% | 48 to 79 | — | — | — | — |
| **Primary period: LD versus DD; $n$ = LD / DD, medians in days, Cliff $\delta$ = DD − LD** | | | | | | | |
| Full eligible range | 28 / 26 | LD 16; DD 11 | $\delta=-0.43$ | $U=5.2 \times 10^{2}$ | — | 0.0071 | — |
| Common 8 to 15.47-d range | 25 / 25 | LD 12; DD 11 | $\delta=-0.13$ | $U=3.5 \times 10^{2}$ | — | 0.44 | — |
| **Prevalence contrast: DD − LD; 95% intervals (%), odds ratio = LD / DD** | | | | | | | |
| Any >8-d peak | — | 8.2% | −12 to 28 | OR=0.66 | — | 0.45 | — |
| 10 to 17-d component | — | 8.6% | −14 to 30 | OR=0.70 | — | 0.49 | — |
| **Age associations within sex; Pearson correlation** | | | | | | | |
| Primary period · F | 33 | — | — | $r=0.54$ | 31 | 0.0011 | 0.0073 |
| Primary period · M | 21 | — | — | $r=0.28$ | 19 | 0.22 | 0.44 |
| Relative 10 to 17-d power · F | 42 | — | — | $r=-0.41$ | 40 | 0.0074 | 0.037 |
| Relative 10 to 17-d power · M | 33 | — | — | $r=-0.16$ | 31 | 0.37 | 0.49 |
| **Primary-period regression; estimates and SE in days** | | | | | | | |
| Intercept | 54 | 15 | 0.93 | $t=16$ | 49 | $1.3 \times 10^{-21}$ | $2.6 \times 10^{-20}$ |
| DD condition | 54 | −2.3 | 1.3 | $t=-1.7$ | 49 | 0.087 | 0.22 |
| Male | 54 | −0.32 | 1.2 | $t=-0.27$ | 49 | 0.79 | 0.81 |
| Age (1 SD) | 54 | 1.9 | 0.93 | $t=2.1$ | 49 | 0.044 | 0.15 |
| Age × male | 54 | −0.84 | 1.2 | $t=-0.70$ | 49 | 0.49 | 0.61 |
| **Relative-power regression; estimates and SE in fractional power** | | | | | | | |
| Intercept | 75 | 0.53 | 0.046 | $t=11$ | 70 | $1.6 \times 10^{-17}$ | $1.6 \times 10^{-16}$ |
| DD condition | 75 | 0.11 | 0.063 | $t=1.8$ | 70 | 0.073 | 0.21 |

| Analysis / group | $n$ | Estimate | SE / interval | Statistic | df | $P$ | BH $q$ |
| --- | --- | --- | --- | --- | --- | --- | --- |
| Male | 75 | −0.027 | 0.060 | $t=-0.46$ | 70 | 0.65 | 0.72 |
| Age (1 SD) | 75 | −0.11 | 0.052 | $t=-2.1$ | 70 | 0.042 | 0.15 |
| Age × male | 75 | 0.069 | 0.064 | $t=1.1$ | 70 | 0.28 | 0.45 |
| **Sex comparisons: female − male medians; $n$ = female / male; periods in days** | | | | | | | |
| Period · All | 33 / 21 | 1.8 | — | $U=4.1 \times 10^2$ | — | 0.30 | 0.45 |
| Period · LD | 19 / 9 | −3.9 | — | $U=80$ | — | 0.81 | 0.81 |
| Period · DD | 14 / 12 | 1.4 | — | $U=1.0 \times 10^2$ | — | 0.32 | 0.45 |
| Power · All | 42 / 33 | 0.0096 | — | $U=7.4 \times 10^2$ | — | 0.65 | 0.72 |
| Power · LD | 25 / 16 | 0.30 | — | $U=2.6 \times 10^2$ | — | 0.10 | 0.22 |
| Power · DD | 17 / 17 | −0.053 | — | $U=1.1 \times 10^2$ | — | 0.27 | 0.45 |

Robust peaks require global false-alarm probability ≤0.05 and ≥2 cycles. Common support retains already-significant peaks within >8 to 15.47 days without retesting. Relative power is 10 to 17-day power divided by eligible >8-day power. Age scaling (mean, SD): period, 42 and 21 weeks; power, 41 and 23 weeks. Regressions include condition, sex, age and age × sex; female LD is the reference. Tests are two-sided; sex comparisons use female-first $U$. BH correction spans 20 demographic tests. LD-DD differences are confounded by recording support, site and modality. Full definitions and interval methods are in Supplementary Methods.

**Supplementary Table 3. Reproducibility and correspondence of behavioral rhythms.**

| Analysis / group | Support | Estimate / summary | Statistic | $P$ | Additional result |
| --- | --- | --- | --- | --- | --- |
| **First- and second-ranked spectral-power peaks** | | | | | |
| LD · First | 35 candidates | 28 robust peaks | — | — | — |
| LD · Second | 19 candidates | 14 robust peaks | — | — | — |
| DD · First | 28 candidates | 26 robust peaks | — | — | — |
| DD · Second | 6 candidates | 4 robust peaks | — | — | — |
| **Harmonic structure and held-out recurrence** | | | | | |
| Within-mouse 2:1 harmonic relation | $n=18$ paired peaks | Median $H=0.17$; 28% with $H \le 0.10$ | — | 0.0092 | — |
| Second-half fixed-frequency validation | 7/42 selected in first half | 1/7 nominal; 0/7 BH-significant | — | — | — |
| Aggregate second-half fit | $n=7$ | Mean partial $R^2=0.19$ | — | 0.18 | — |
| **Population peak structure** | | | | | |
| Period dispersion | 26 / 28 DD / LD | SD 3.0 / 5.3 d; $F(1,52)=14$ | — | 0.00048 | — |
| Frequency distance from 14.765294 d | 26 / 28 DD / LD | Medians 0.022 / 0.018 cycles/d; $U_{\mathrm{DD}}=3.9 \times 10^2$ | — | 0.68 | — |
| **Matched wheel-running, drinking and feeding records** | | | | | |
| Wheel running | 28/41 robust / all | 68%; period 16 d | — | — | Power 0.51 |
| Drinking | 10/41 robust / all | 24%; period 15 d | — | — | Power 0.65 |
| Feeding | 12/41 robust / all | 29%; period 15 d | — | — | Power 0.60 |
| **Within-mouse correspondence; Spearman correlation and paired Wilcoxon test** | | | | | |
| Wheel running / Drinking | 10 | Median $\lvert\Delta\text{period}\rvert$ 2.1 d | $\rho=0.65$ | 0.041 | $W=27$; $P=1.0$ |
| Wheel running / Feeding | 12 | Median $\lvert\Delta\text{period}\rvert$ 2.3 d | $\rho=0.46$ | 0.14 | $W=18$; $P=0.11$ |
| Drinking / Feeding | 10 | Median $\lvert\Delta\text{period}\rvert$ 1.4 d | $\rho=0.012$ | 0.97 | $W=16$; $P=0.50$ |

Peaks are ranked by spectral power, separately from the prominence-based primary peak. Multiple peaks within a mouse are not independent. Held-out tests select frequencies in the first half and test them in the second half. Modality comparisons use matched mice; $P$ values are two-sided.

**Supplementary Table 4. SCN phase organization and matched behavior.**

| Analysis / group | $n$ | Estimate | Additional information | Statistic | $P$ | BH $q$ |
|---|---|---|---|---|---|---|
| **Regional phase gaps; estimates are medians, $n$ = sample-regions** | | | | | | |
| amSCN · 12:12 LD | 4 | Signed 2.1 h | Absolute 2.1 h; ≥6 h: 0 | — | — | — |
| amSCN · LDLD | 9 | Signed 4.9 h | Absolute 4.9 h; ≥6 h: 3 | — | — | — |
| amSCN · All | 13 | Signed 3.4 h | Absolute 3.4 h; ≥6 h: 3 | — | — | — |
| pSCN · 12:12 LD | 5 | Signed −1.3 h | Absolute 1.3 h; ≥6 h: 0 | — | — | — |
| pSCN · LDLD | 7 | Signed −1.7 h | Absolute 1.7 h; ≥6 h: 0 | — | — | — |
| pSCN · All | 12 | Signed −1.5 h | Absolute 1.5 h; ≥6 h: 0 | — | — | — |
| **Schedule comparisons; $n$ = LD / LDLD** | | | | | | |
| amSCN | 4 / 9 | 2.8 h | LDLD − LD | $U=7.0$ | 0.11 | 0.11 |
| pSCN | 5 / 7 | −0.39 h | LDLD − LD | $U=28$ | 0.11 | 0.11 |
| **Phase ordering and paired regions** | | | | | | |
| Anterior $D$ later than $V$ | 13/13 | Binomial successes = 13 | — | — | 0.00024 | — |
| Posterior $D$ earlier than $V$ | 12/12 | Binomial successes = 12 | — | — | 0.00049 | — |
| Paired amSCN minus pSCN | 11 pairs | Median 5.0 h; $W=0$ | — | — | 0.00098 | — |
| **Behavioral ipSNR associations; statistic column gives exact permutation count** | | | | | | |
| amSCN | 9 | $\rho=0.77$ | Leave-one-out 0.67 to 0.88 | 362880 | 0.021 | 0.043 |
| pSCN | 7 | $\rho=-0.071$ | Leave-one-out −0.49 to 0.20 | 5040 | 0.91 | 0.91 |
| **Genotype sensitivity in LDLD; $n$ = Vip / non-Vip** | | | | | | |
| amSCN signed gap | 2 / 7 | −2.1 h | Vip − non-Vip | $U=4.0$ | 0.50 | 0.50 |
| pSCN signed gap | 2 / 5 | 1.4 h | Vip − non-Vip | $U=9.0$ | 0.19 | 0.50 |
| amSCN large-gap prevalence | 2 / 7 | — | Vip − non-Vip | OR=0 | 0.50 | 0.50 |

Positive gaps indicate $D$ later than $V$. Exclusions: F2654, M2968 amSCN and M2771 pSCN; M2831 has no pSCN recording; other regions were retained. Counts are regions, not cells. ipSNR uses the final seven calendar days (Methods); leave-one-out ranges are descriptive. Tests are two-sided: Mann-Whitney $U$ (schedule/genotype), exact binomial (ordering), Wilcoxon (paired regions), exact permutation (ipSNR), and Fisher (genotype prevalence). BH families separately comprise two schedule, two ipSNR and three genotype tests. The ipSNR analysis is exploratory; only two *Vip*-Cre cases per region preclude an equivalence claim. QC and metric definitions are in Methods.

**Supplementary Table 5. Direct lunar and geomagnetic associations.**

| Scope / endpoint | Mice / units | Effect | 95% interval | Null statistic | $P$ | BH $q$ |
|---|---|---|---|---|---|---|
| **Original timing batches** | | | | | | |
| All · Lunar (%) | 75 / 7 | −1.4 | −7.9 to 5.3 | −1.4 | 0.87 | 0.87 |
| All · Field $r$ | 75 / 7 | 0.049 | −0.057 to 0.16 | 0.049 | 0.34 | 0.87 |
| LD · Lunar (%) | 41 / 3 | 2.6 | −6.1 to 15 | 2.6 | 0.67 | 0.87 |
| LD · Field $r$ | 41 / 3 | −0.044 | −0.17 to 0.050 | −0.044 | 0.46 | 0.87 |
| DD · Lunar (%) | 34 / 4 | −4.4 | −13 to 2.8 | −4.4 | 0.77 | 0.87 |
| DD · Field $r$ | 34 / 4 | 0.12 | −0.017 to 0.25 | 0.12 | 0.13 | 0.78 |
| **Overlapping recording windows grouped within site** | | | | | | |
| All · Lunar (%) | 75 / 5 | −1.2 | −7.5 to 7.4 | −1.2 | 0.77 | 0.92 |
| All · Field $r$ | 75 / 5 | 0.0050 | −0.095 to 0.093 | 0.0050 | 0.92 | 0.92 |
| LD · Lunar (%) | 41 / 3 | 2.6 | −6.1 to 15 | 2.6 | 0.68 | 0.92 |
| LD · Field $r$ | 41 / 3 | −0.044 | −0.17 to 0.050 | −0.044 | 0.44 | 0.89 |
| DD · Lunar (%) | 34 / 2 | −6.8 | −11 to −2.2 | −6.8 | 0.28 | 0.89 |
| DD · Field $r$ | 34 / 2 | 0.079 | −0.00099 to 0.16 | 0.079 | 0.38 | 0.89 |
| **Overlapping recording windows grouped across sites** | | | | | | |
| All · Lunar (%) | 75 / 4 | −0.26 | −6.7 to 9.4 | −0.26 | 0.95 | 0.95 |
| All · Field $r$ | 75 / 4 | −0.017 | −0.13 to 0.086 | −0.017 | — | — |
| LD · Lunar (%) | 41 / 3 | 2.6 | −6.1 to 15 | 2.6 | 0.67 | 0.89 |
| LD · Field $r$ | 41 / 3 | −0.044 | −0.17 to 0.050 | −0.044 | 0.46 | 0.89 |
| DD · Lunar (%) | 34 / 2 | −6.8 | −11 to −2.2 | −6.8 | 0.28 | 0.89 |
| DD · Field $r$ | 34 / 2 | 0.079 | −0.00099 to 0.16 | 0.079 | — | — |
| **Leave-one-batch-out sensitivity; effects are ranges, not intervals** | | | | | | |
| All · Field $r$ | 7 omissions | 0.0091 to 0.086 | Sign retained: Yes | — | — | — |
| All · Lunar (%) | 7 omissions | −4.1 to 1.1 | Sign retained: No | — | — | — |
| DD · Field $r$ | 4 omissions | 0.062 to 0.18 | Sign retained: Yes | — | — | — |
| DD · Lunar (%) | 4 omissions | −7.5 to −0.43 | Sign retained: Yes | — | — | — |
| LD · Field $r$ | 3 omissions | −0.091 to 0.021 | Sign retained: No | — | — | — |
| LD · Lunar (%) | 3 omissions | −3.4 to 6.9 | Sign retained: No | — | — | — |

Lunar effect is New/Full Moon minus quarter activity, as a percentage of each mouse’s mean. Field effect is Pearson $r$ from the equal-unit mean Fisher $z$; its null statistic is mean Fisher $z$. Complete-day counts retain zeros. Two-sided rotation/shift tests preserve timing units; intervals bootstrap whole units. BH families comprise six original-batch, six within-site and four across-site tests. Across-site pooled/DD field nulls are unavailable because Neicheng lacks the common span.

**Supplementary Table 6. Environmental harmonic phase analyses.**

| Reference | Order | ≥2 cycles ($n$) | Mean $R^2$ ± SEM | $R$ (95% interval) | Rotation $P$ | BH $q$ |
| --- | --- | --- | --- | --- | --- | --- |
| **All mice** | | | | | | |
| Semilunar | 1:1 | 75 | 0.087 ± 0.0093 | 0.16 (0.033 to 0.42) | 0.51 | 0.73 |
| Semilunar | 2:1 | 75 | 0.063 ± 0.0075 | 0.18 (0.048 to 0.42) | 0.26 | 0.63 |
| Semilunar | 1:2 | 18 | 0.18 ± 0.019 | 0.19 (0.13 to 0.42) | 0.37 | 0.67 |
| Field 14.77 d | 1:1 | 75 | 0.087 ± 0.0093 | 0.19 (0.048 to 0.43) | 0.19 | 0.58 |
| Field 14.77 d | 2:1 | 75 | 0.064 ± 0.0073 | 0.23 (0.10 to 0.40) | 0.075 | 0.58 |
| Field 14.77 d | 1:2 | 18 | 0.18 ± 0.019 | 0.061 (0.032 to 0.35) | 0.92 | 0.97 |
| Field 27.28 d | 1:1 | 18 | 0.17 ± 0.019 | 0.18 (0.046 to 0.41) | 0.45 | 0.73 |
| Field 27.28 d | 2:1 | 75 | 0.081 ± 0.0092 | 0.22 (0.040 to 0.48) | 0.36 | 0.67 |
| Field 27.28 d | 1:2 | 0 | 0.24 ± 0.023 | 0.24 (0.083 to 0.46) | 0.16 | 0.58 |
| **LD** | | | | | | |
| Semilunar | 1:1 | 41 | 0.079 ± 0.013 | 0.025 (0.025 to 0.81) | 0.97 | 0.97 |
| Semilunar | 2:1 | 41 | 0.058 ± 0.010 | 0.13 (0.10 to 0.69) | 0.63 | 0.73 |
| Semilunar | 1:2 | 18 | 0.15 ± 0.025 | 0.14 (0.14 to 0.46) | 0.62 | 0.73 |
| Field 14.77 d | 1:1 | 41 | 0.081 ± 0.013 | 0.19 (0.11 to 0.83) | 0.30 | 0.67 |
| Field 14.77 d | 2:1 | 41 | 0.053 ± 0.0092 | 0.22 (0.028 to 0.60) | 0.16 | 0.58 |
| Field 14.77 d | 1:2 | 18 | 0.15 ± 0.025 | 0.14 (0.040 to 0.44) | 0.65 | 0.73 |
| Field 27.28 d | 1:1 | 18 | 0.14 ± 0.024 | 0.17 (0.12 to 0.39) | 0.46 | 0.73 |
| Field 27.28 d | 2:1 | 41 | 0.076 ± 0.013 | 0.066 (0.066 to 0.78) | 0.94 | 0.97 |
| Field 27.28 d | 1:2 | 0 | 0.17 ± 0.028 | 0.47 (0.44 to 0.54) | 0.031 | 0.42 |
| **DD** | | | | | | |

| **Reference** | **Order** | **≥2 cycles ($n$)** | **Mean $R^2$ ± SEM** | **$R$ (95% interval)** | **Rotation $P$** | **BH $q$** |
| --- | --- | --- | --- | --- | --- | --- |
| Semilunar | 1:1 | 34 | 0.096 ± 0.014 | 0.39 (0.13 to 0.56) | 0.18 | 0.58 |
| Semilunar | 2:1 | 34 | 0.070 ± 0.011 | 0.24 (0.046 to 0.67) | 0.48 | 0.73 |
| Semilunar | 1:2 | 0 | 0.22 ± 0.029 | 0.29 (0.085 to 0.64) | 0.61 | 0.73 |
| Field 14.77 d | 1:1 | 34 | 0.094 ± 0.013 | 0.30 (0.11 to 0.51) | 0.14 | 0.58 |
| Field 14.77 d | 2:1 | 34 | 0.077 ± 0.011 | 0.34 (0.16 to 0.62) | 0.17 | 0.58 |
| Field 14.77 d | 1:2 | 0 | 0.23 ± 0.029 | 0.30 (0.11 to 0.65) | 0.56 | 0.73 |
| Field 27.28 d | 1:1 | 0 | 0.21 ± 0.029 | 0.39 (0.22 to 0.55) | 0.35 | 0.67 |
| Field 27.28 d | 2:1 | 34 | 0.088 ± 0.013 | 0.48 (0.34 to 0.63) | 0.0053 | 0.14 |
| Field 27.28 d | 1:2 | 0 | 0.32 ± 0.032 | 0.17 (0.061 to 0.68) | 0.24 | 0.63 |

The 27 comparisons comprise three references × three locking orders × three cohorts. $R$ describes mouse-phase concentration; $P$ uses 10,000 whole-timing-batch rotations, with BH correction across all 27 tests. Order $m$:$n$ fits counts to $m/n$ times reference phase. Direct tests are in Supplementary Table 5.

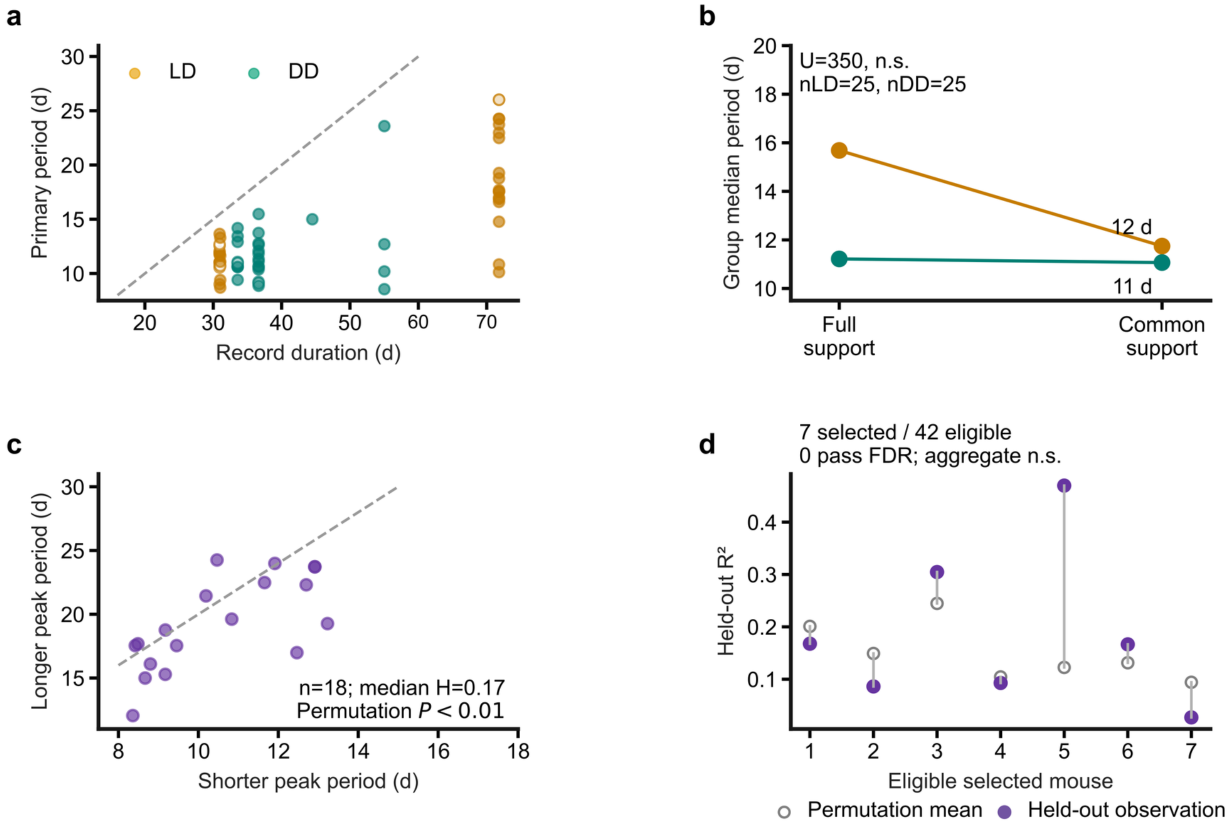


**Supplementary Figure 1. Recording support and independent recurrence checks. (a)** Recording duration versus primary period. Filled points denote robust peaks and open points denote non-robust fallback peaks; the dashed line marks two observed cycles. **(b)** LD and DD median periods using the full eligible range and the range detectable in all recordings (>8 to 15.47 days). The latter comparison uses each mouse’s most prominent already-significant peak within the common range without recalculating false-alarm probabilities. **(c)** Shorter and longer within-mouse periods; the dashed line marks an exact 2:1 period relationship. Harmonic deviation is $H=|T_{\text{long}}/T_{\text{short}}-2|$. **(d)** Second-half explained variance at the frequency selected in the first half, compared with the permutation-null mean. The selected frequency was held fixed. No held-out result survived false-discovery-rate correction. Full tests are reported in Supplementary Table 2 (recording support) and Supplementary Table 3 (harmonic structure and held-out recurrence).

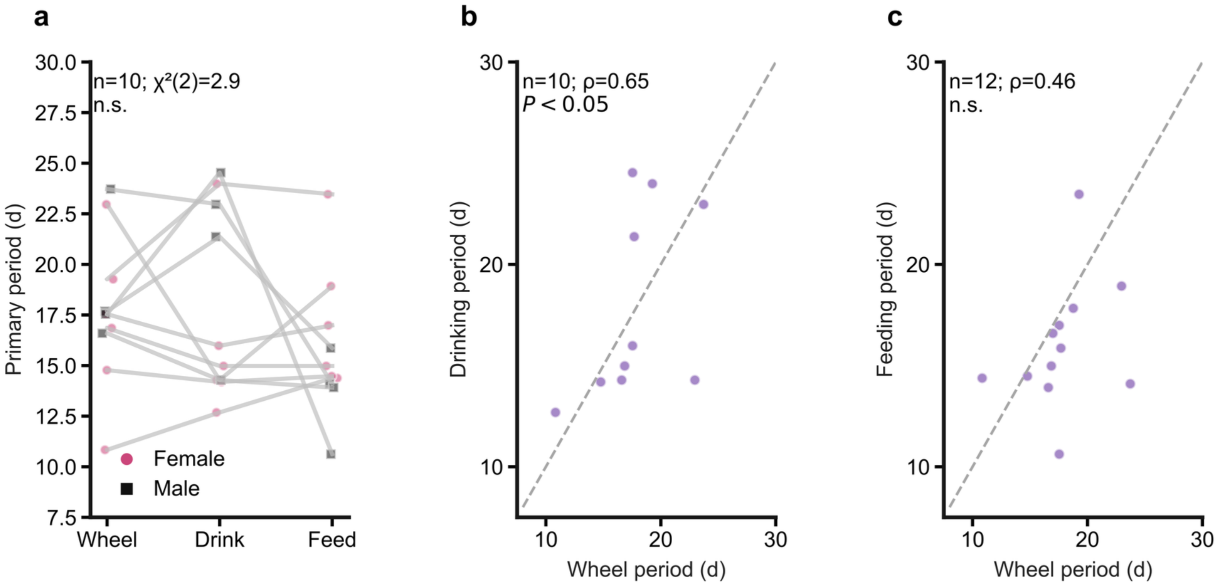


**Supplementary Figure 2. Correspondence among wheel-running, drinking and feeding rhythms.** **(a)** Primary periods for mice with robust peaks in all three readouts; lines connect measurements from the same mouse. The Friedman statistic and sample size are shown. Pink circles and black squares denote females and males, respectively. **(b, c)** Wheel-running period versus drinking and feeding period, respectively, with Spearman correlations. Eligibility differs between complete-triplet and pairwise comparisons. Frequencies were not reselected for these comparisons. Complete estimates, including nonsignificant comparisons, are reported in Supplementary Table 3.

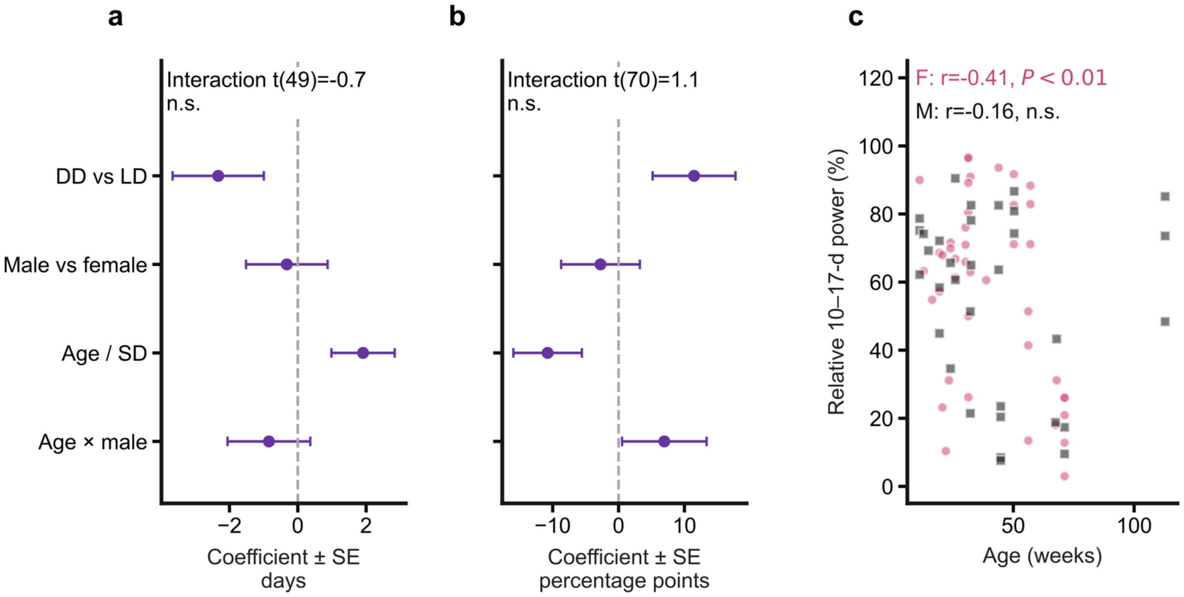


**Supplementary Figure 3. Age and sex associations with behavioral period and power. (a, b)** Ordinary least-squares regression coefficients and standard errors for primary period and relative 10 to 17-day power, respectively. Models include condition, sex, age, and the age-by-sex interaction, without a batch term. Age coefficients are expressed per model-specific standard deviation of age. **(c)** Unadjusted within-sex associations between age and relative power, with age in weeks. Pink circles and black squares denote females and males, respectively. Interaction statistics and within-sex Pearson correlations are shown. These observational analyses do not isolate age from all cohort differences. Full coefficients, degrees of freedom, and multiple-testing corrections are reported in Supplementary Table 2.

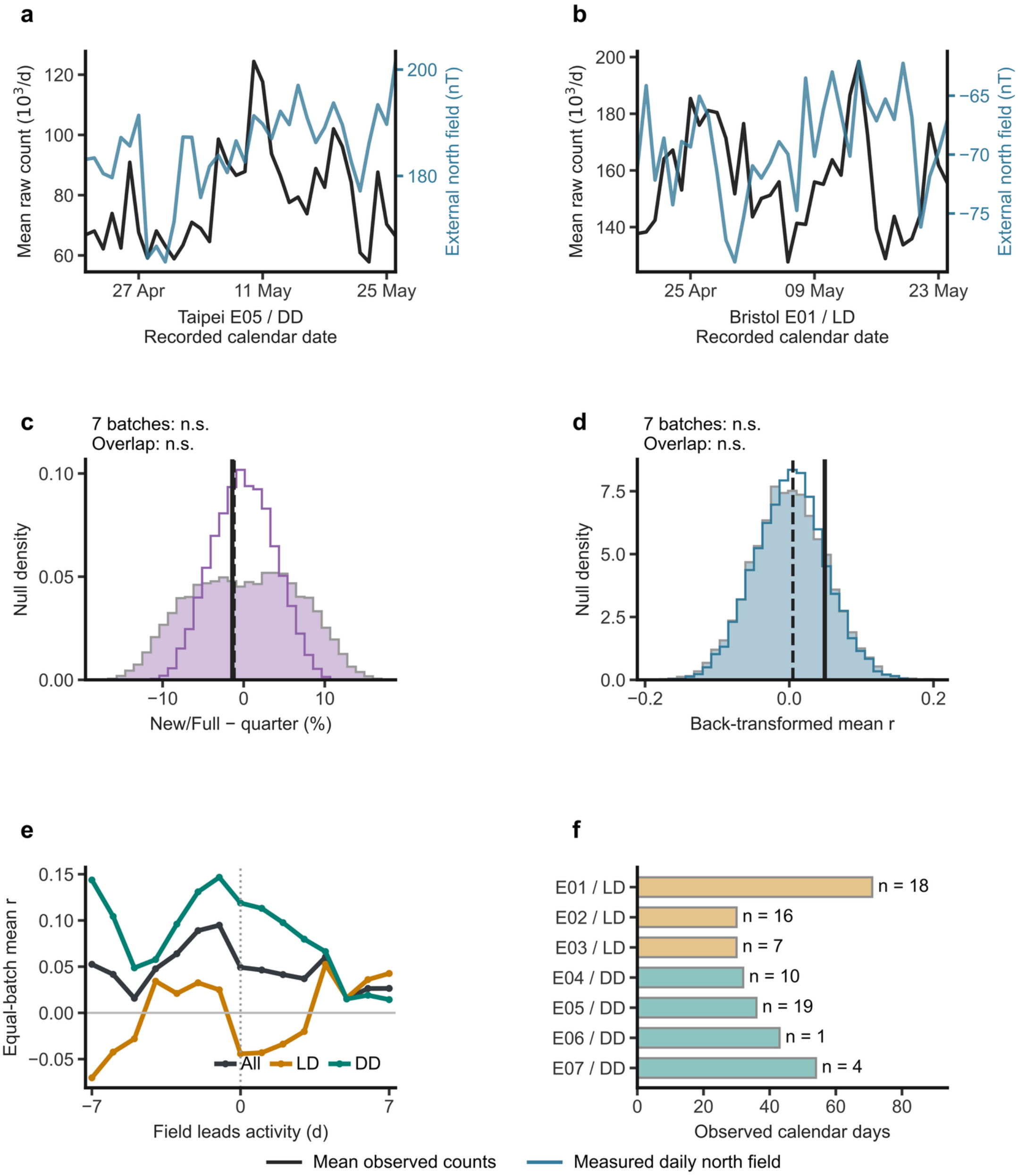


**Supplementary Figure 4. Direct observed environmental associations and calendar dependence.** **(a, b)** Mean raw daily activity across mice with available observations in the Taipei E05 and Bristol E01 batches, overlaid with calendar-matched measured daily external north-field variation. Each panel shows the first 36 calendar days. These are fixed batch examples, not examples selected for strong alignment. Counts were not smoothed, filtered, detrended or phase-shifted; zero counts were retained and missing dates were not imputed. The number of mice contributing to the mean may vary across dates. **(c, d)** Original seven-recording-window and five site-overlap-history randomization nulls for lunar contrast and observed-field correlation. Filled versus outline histograms and solid versus dashed observed lines denote the original and overlap schemes. Each null uses 10,000 randomizations. Annotations report two-sided $P$ and BH $q$ across six endpoint-by-scope tests within each scheme. **(e)** Descriptive field correlations at fixed lags from −7 to +7 days; positive lag pairs earlier field with later activity. No best-lag test is performed. **(f)** Observed calendar-day coverage; $n$ is the number of mice, not independent exposures. The original Taipei histories overlap, and site, condition, calendar, acquisition modality and cohort characteristics remain confounded.

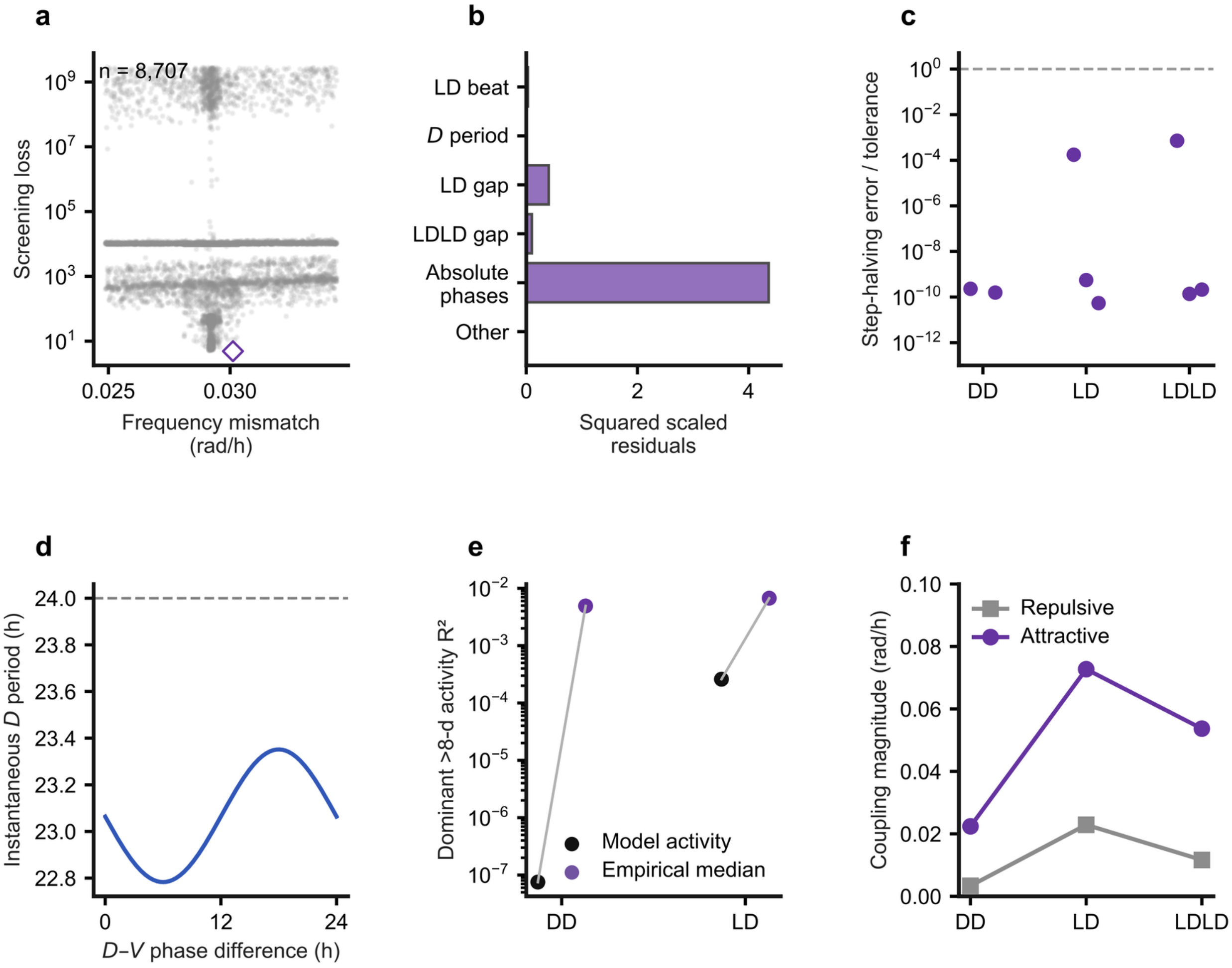


**Supplementary Figure 5. Model calibration and numerical validation.** **(a)** Fitting errors across candidate parameter sets, with the selected fit marked by a diamond. Values shown were calculated after 180 settling days and 240 analysis days; final selection used longer simulations with 500 settling days and 720 analysis days. The spread of candidates does not represent parameter uncertainty. **(b)** Contributions of individual calibration targets to the total fitting error. **(c)** Changes in model outputs when the integration step was halved, expressed relative to the predefined numerical tolerance. Values below one meet this tolerance; numerically zero values are displayed at $10^{-13}$. **(d)** Instantaneous period of the dorsal oscillator in DD. **(e)** Spectral power of simulated activity compared with empirical medians, showing that matching oscillator dynamics does not necessarily reproduce behavioral power. **(f)** Fitted strengths of attractive and repulsive coupling, plotted as positive magnitudes; their signs are specified in the model equations. The mean intrinsic angular frequency and total DD coupling were held fixed, while the frequency difference and remaining fitted parameters were optimized. Refinement stopped at the evaluation limit, so the selected fit is the best acceptable candidate evaluated, not a demonstrated global optimum.

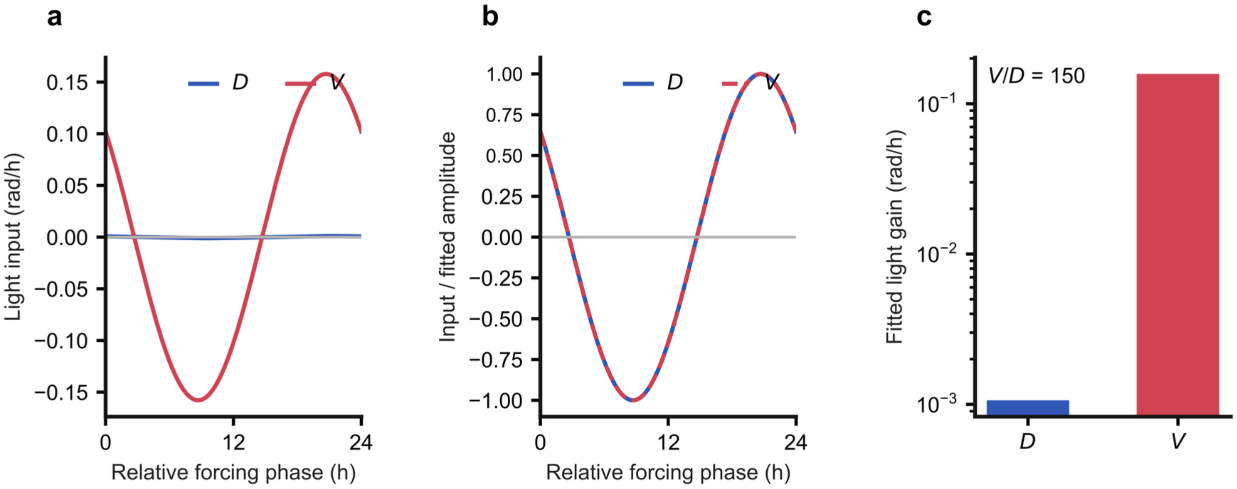



**Supplementary Figure 6. Phase dependence and strength of the fitted light input. (a)** Direct light-input terms for $D$ and $V$ as functions of oscillator phase relative to the daily light cycle. Positive and negative values increase and decrease instantaneous phase velocity, respectively. **(b)** The shared phase-dependent response obtained by dividing each input by its fitted amplitude. **(c)** Fitted light-input amplitudes for $D$ and $V$. Direct light input is zero in darkness. These curves describe terms in the oscillator equations, not phase-response curves measured with light pulses or measures of anatomical innervation or irradiance sensitivity.

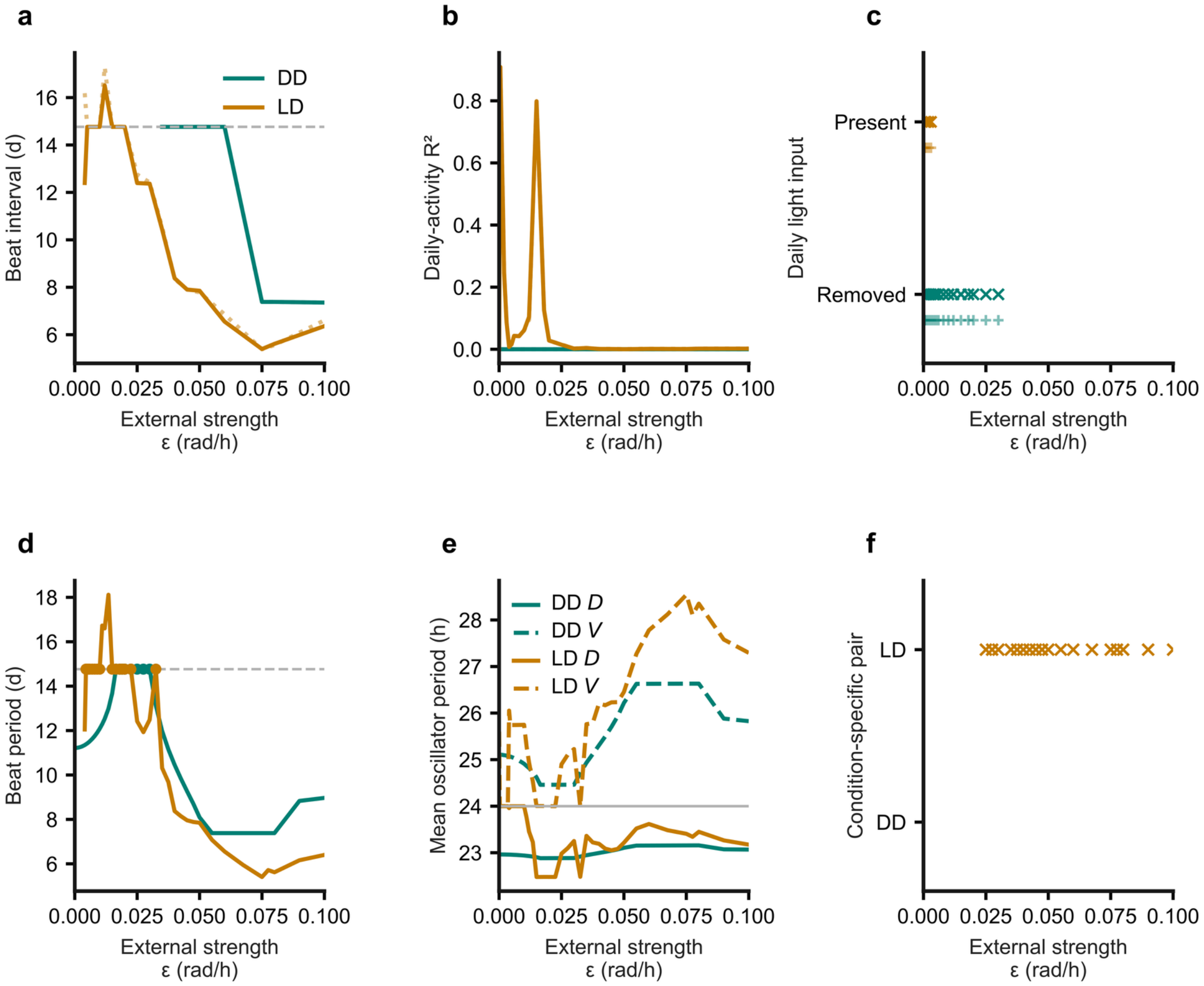


**Supplementary Figure 7. Responses to slow external forcing with and without daily light.** The external signal has a period of 14.765294 days, and its strength increases along the horizontal axis. **(a to c)** Light-only comparison using the fitted LD oscillator pair: intrinsic frequencies, coupling strengths and external forcing are identical, while daily light is either removed or retained. Solid and dotted lines represent two initial states. **(a)** Time between complete *D-V* phase slips. **(b)** Strength of the sinusoidal pattern in daily activity, measured by $R^2$. **(c)** Settings at which sustained phase slipping is absent. Absence of slipping does not itself establish synchronization to the external signal. **(d to f)** Responses using the separately fitted DD and LD coupling strengths; these panels therefore do not isolate the effect of light. **(d)** Beat period calculated from net phase winding, with dots marking settings consistent with 1:1 external synchronization. Gaps indicate fewer than three sustained slips. **(e)** Mean periods of the *D* and *V* oscillators. **(f)** Settings that fail a descriptive check requiring both periods to remain within 18 to 30 h and phase progression to remain nonnegative. This check is a numerical diagnostic, not an additional synchronization criterion. These simulations assess model susceptibility; forcing strength has not been calibrated to measured environmental amplitudes.

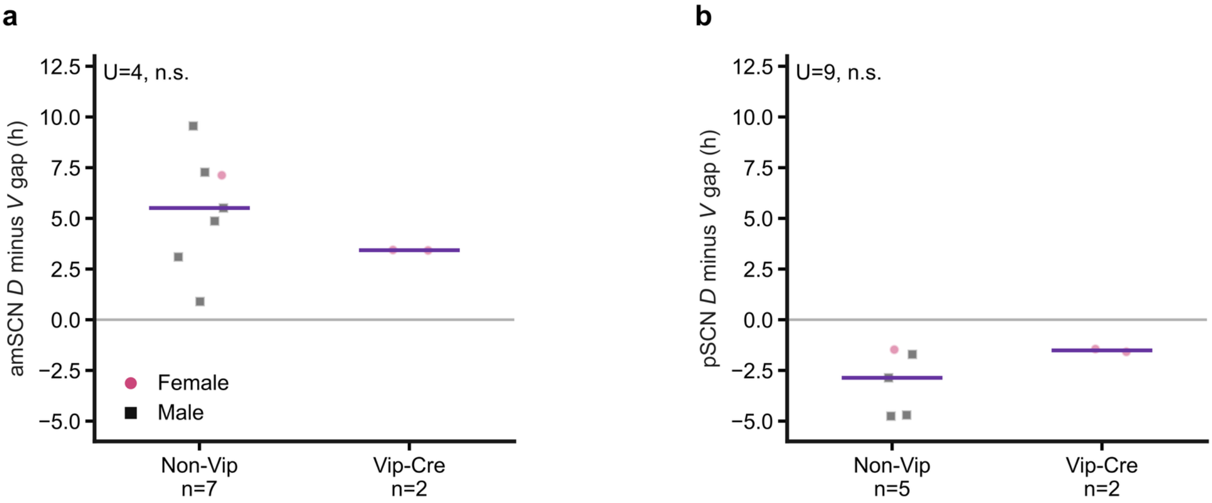


**Supplementary Figure 8. SCN phase organization by genotype under LDLD.** Signed dorsal-minus-ventral ($D-V$) phase gaps in the **(a)** anterior/middle and **(b)** posterior SCN are compared between control and *Vip*-Cre$^{+/-}$;*Bmal1*$^{flx/flx}$ mice. Each point represents one retained SCN region from one mouse. Pink circles indicate females, black squares indicate males, and purple bars show group medians. Panels show the Mann-Whitney $U$ statistic and “n.s.” for nonsignificant comparisons. Exact two-sided $P$ values, Benjamini-Hochberg-adjusted $q$ values, and quality-control exclusions are reported in Supplementary Table 4. After quality control, seven anterior/middle and five posterior control regions were retained, with two *Vip*-Cre$^{+/-}$;*Bmal1*$^{flx/flx}$ samples per region. Nonsignificance does not establish equivalence between genotypes.

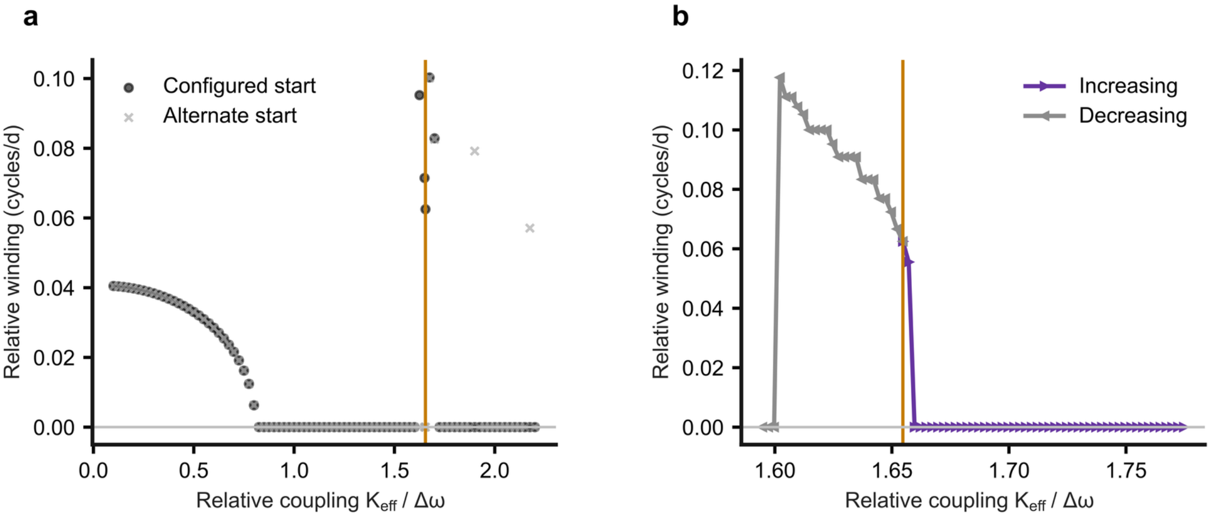


**Supplementary Figure 9. Effects of initial state and coupling history on LD dynamics. (a)** Model responses from two independently specified initial states under the fitted light input. **(b)** Responses as coupling is progressively increased or decreased from the fitted region, using the final state at each step to initialize the next simulation. Orange marks the fitted relative coupling. Intrinsic frequencies and light-response parameters are held constant. The results show that dynamics can depend on the starting state and coupling history, with slipping and locking recurring across the explored range. The transition near the fitted parameters therefore does not establish a single boundary separating these behaviors or, by itself, demonstrate a saddle-node bifurcation.

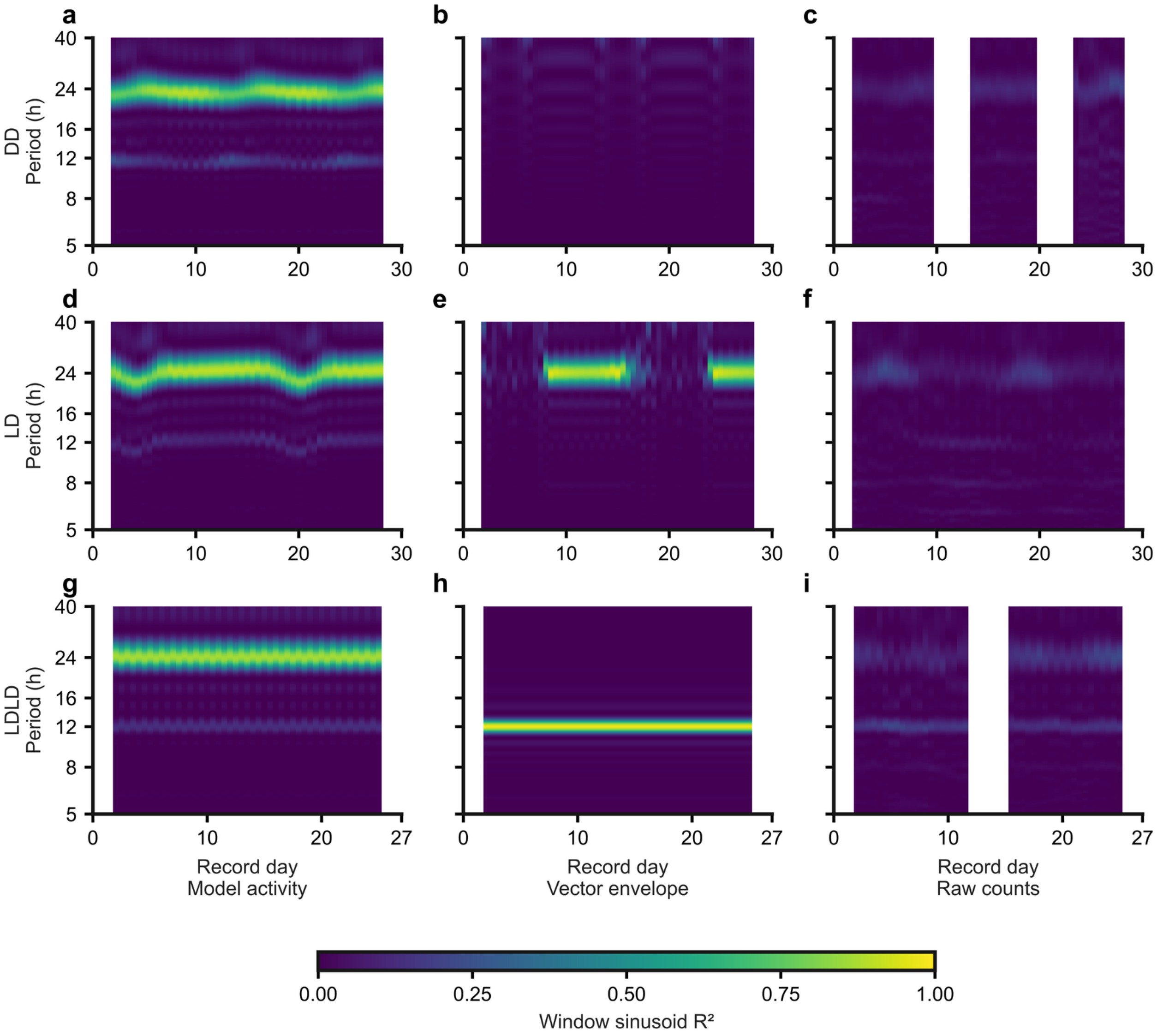


**Supplementary Figure 10. Short-period spectra of simulated and observed activity across time.** Rows show DD **(a to c)**, LD **(d to f)** and LDLD **(g to i)**. Within each row, the columns show simulated activity (80% $D$ + 20% $V$; **a, d, g**), weighted phase-vector amplitude (b, e, h), and raw activity from the first empirical example for each condition in Supplementary Fig. 14 (c, f, i). Spectrograms were calculated in four-day windows advanced by 12 h, covering periods of 5 to 40 h. Color indicates sinusoidal fit strength ($R^2$, 0 to 1) on a shared scale. The period range characterizes short-period structure, not infradian beats. White regions indicate excluded days due to cage change.

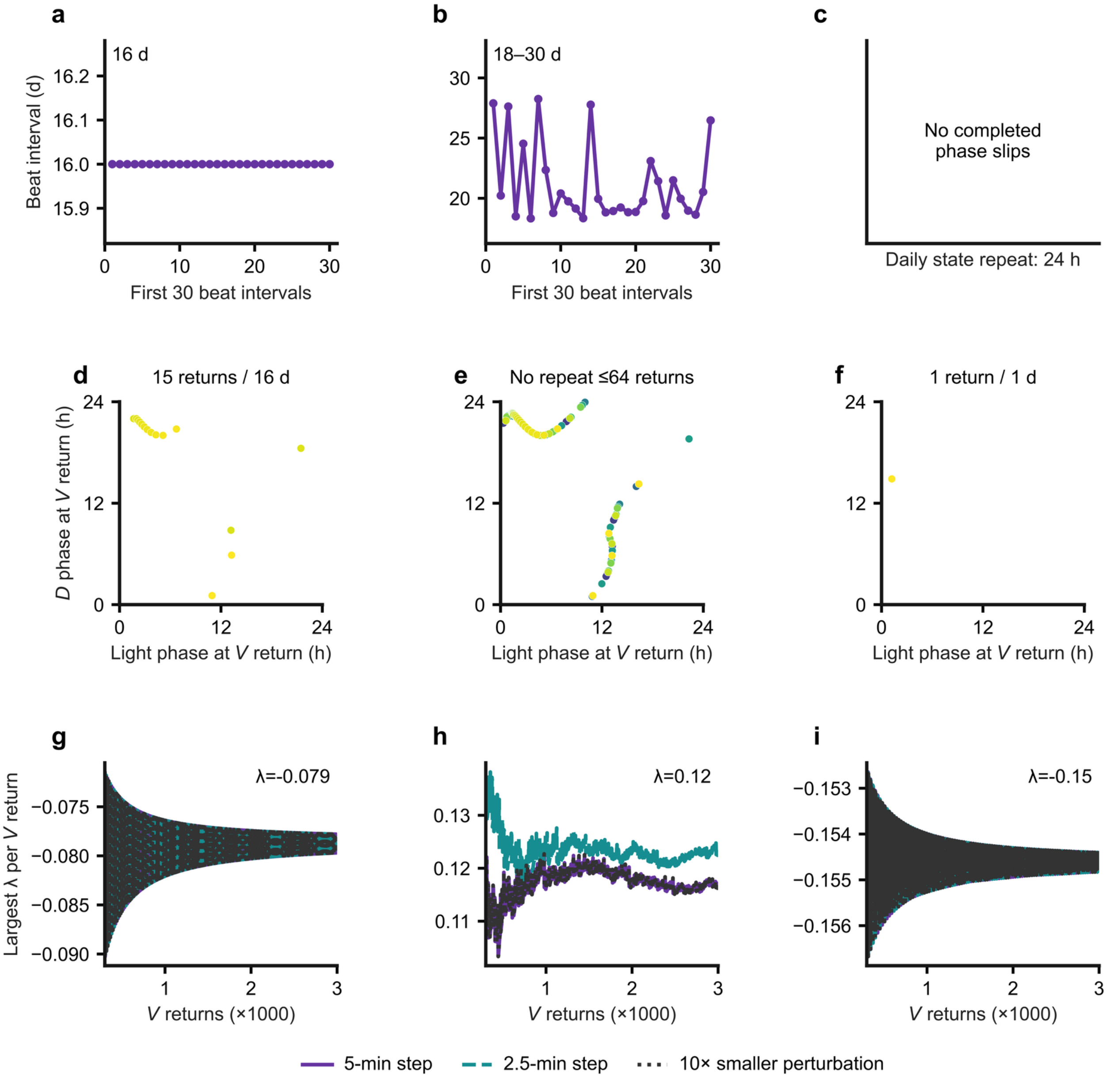


**Supplementary Figure 11. Recurrence and dynamical stability of three LD model states.** Columns show the fitted beating state, irregular slipping near the locking boundary, and daily phase locking. **(a to c)** The first 30 successive complete-slip intervals, with ranges calculated from all retained intervals. The fitted state produces one 16-day beat; near-boundary intervals range from 18 to 30 days, whereas the daily-locked state has no complete slips. **(d to f)** Light phase and $D$ phase sampled whenever $V$ completes a cycle ($V = 0$), with successive returns colored from purple to yellow. The fitted trajectory repeats after 15 $V$ cycles and 16 light cycles; no recurrence was detected within 64 returns for the near-boundary state. **(g to i)** Estimates of the largest Lyapunov exponent over 3,000 returns following 300 settling returns. Numerical checks use half the integration step and a tenfold smaller initial perturbation. The estimated exponents are −0.079, 0.12 and −0.15 per $V$ return, respectively. Negative values indicate convergence of nearby trajectories; the positive near-boundary estimate indicates sensitivity to initial conditions in the model, consistent with chaotic dynamics.

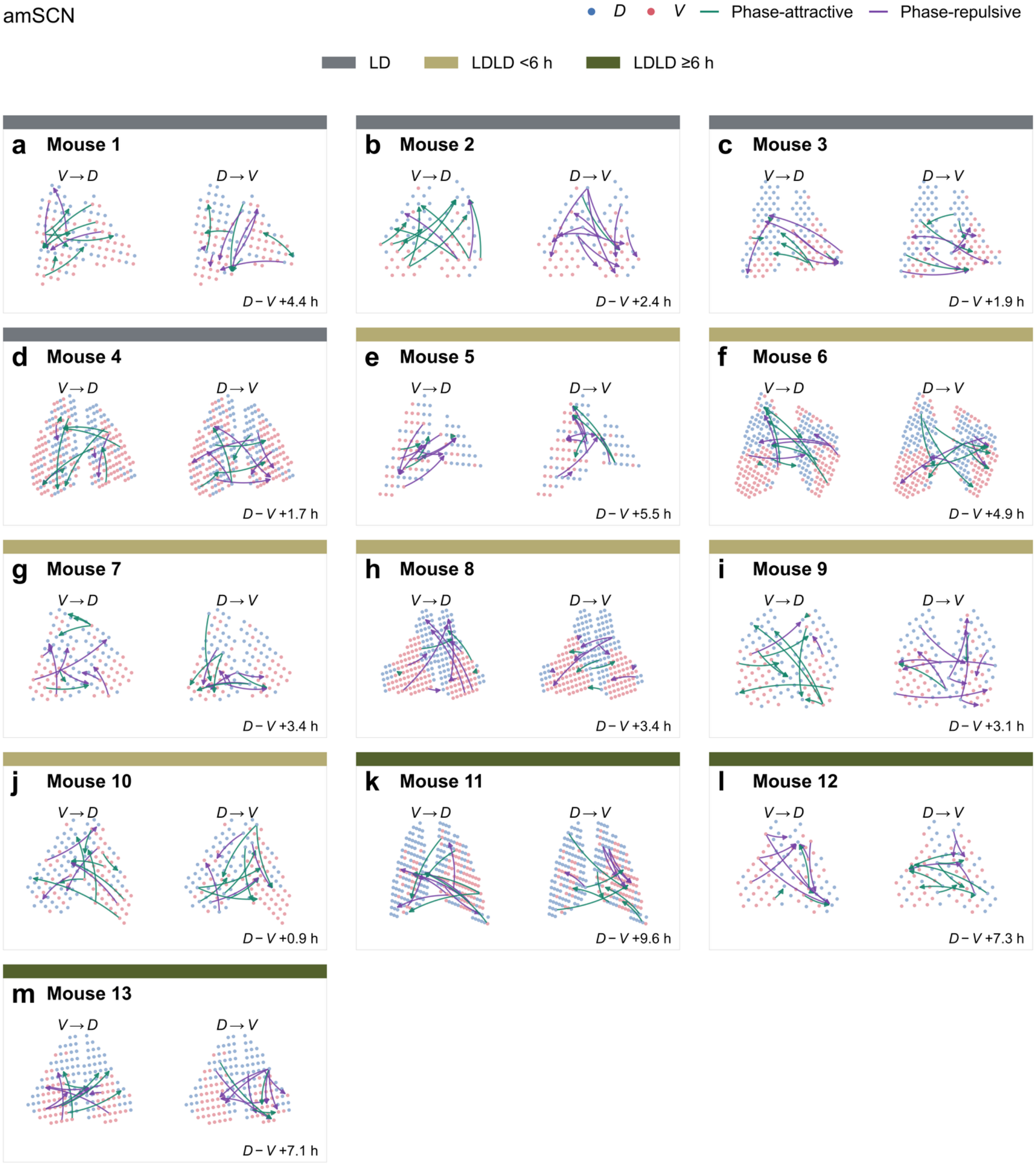


**Supplementary Figure 12. Individual directed phase-interaction networks in the anterior/middle SCN. (a to m)** All 13 retained regions are shown: 4 LD, 6 LDLD with an absolute anterior $D-V$ gap <6 h, and 3 LDLD with a gap ≥6 h. Panels are ordered by group and then by decreasing signed regional gap, as in Fig. 4b. Header strips identify groups, and the signed gap is shown for each sample. Registered dorsal (blue) and ventral (red) micro-ROIs are shown in separate $V \rightarrow D$ and $D \rightarrow V$ views on the same spatial scale. Arrows point from sender to receiver. Teal and purple denote positive (phase-attractive) and negative (phase-repulsive) coefficients, respectively, from the 72-h phase-LASSO fit. Each view shows up to 12 nonzero cross-cluster coefficients ranked by absolute magnitude, with ties resolved by ROI identifier. Arrow widths are fixed. This selection is for display, not a significance threshold; all fitted cross-cluster coefficients are retained in the numerical summaries. Mouse numbers are shared with Supplementary Fig. 13. Arrows represent inferred phase interactions, not demonstrated synaptic connections.

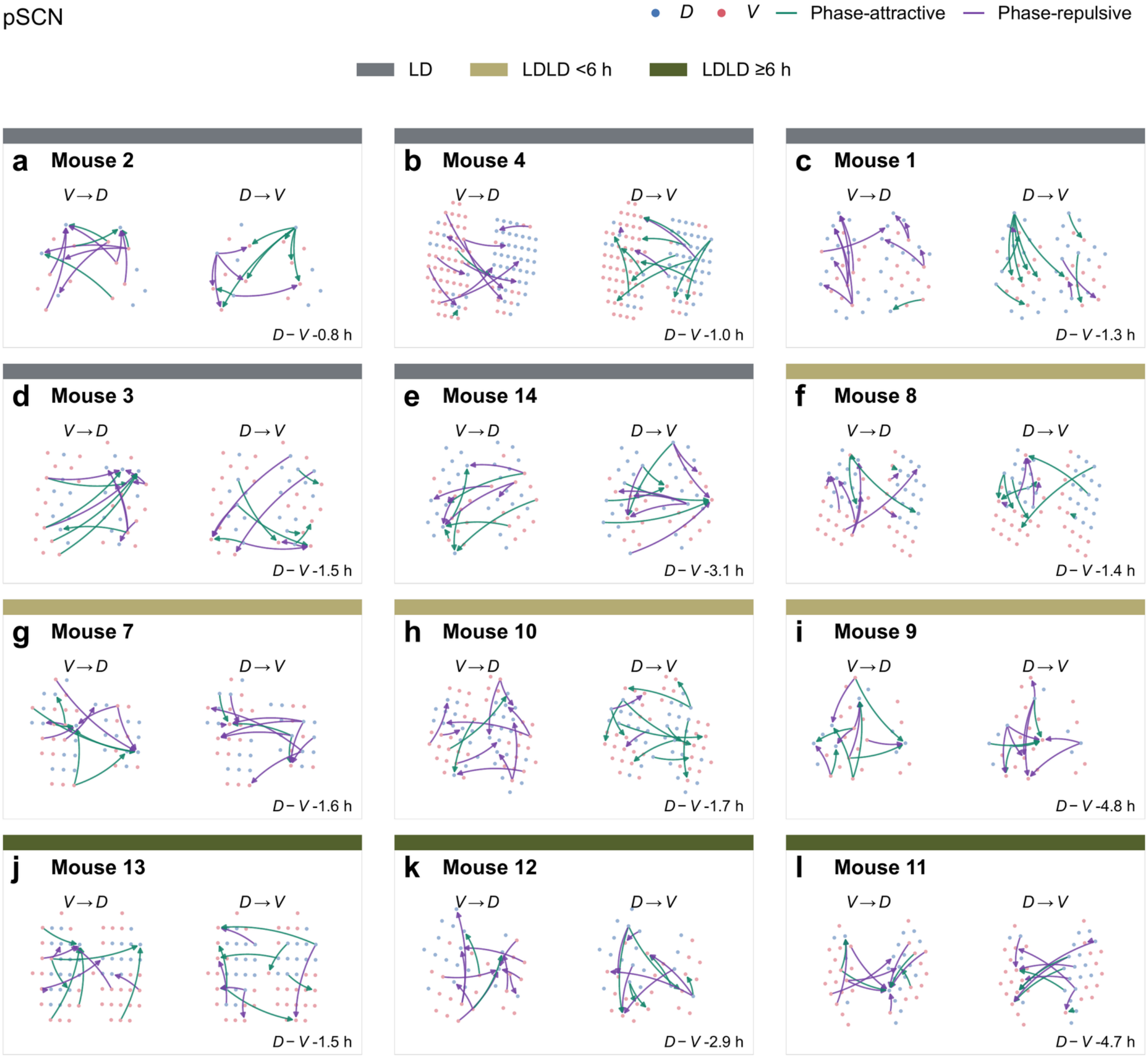



**Supplementary Figure 13. Individual directed phase-interaction networks in the posterior SCN. (a to l)** All 12 retained regions are shown: 5 LD, 4 LDLD with an absolute anterior $D-V$ gap <6 h, and 3 LDLD with a gap ≥6 h. LDLD groups are defined by each mouse’s anterior gap, not its posterior gap. Within each group, regions are ordered by decreasing signed posterior gap, as in Fig. 4b. The displayed gaps are signed posterior $D-V$ acrophase differences. Dorsal and ventral micro-ROI colors, $V \rightarrow D$ and $D \rightarrow V$ arrow directions, coefficient signs, the 72-h phase-LASSO fit, edge selection, and spatial scale follow Supplementary Fig. 12. Mouse numbers are shared with Supplementary Fig. 12, with the posterior-only mouse appended to the numbering. Arrows represent inferred phase interactions, not demonstrated synaptic connections.

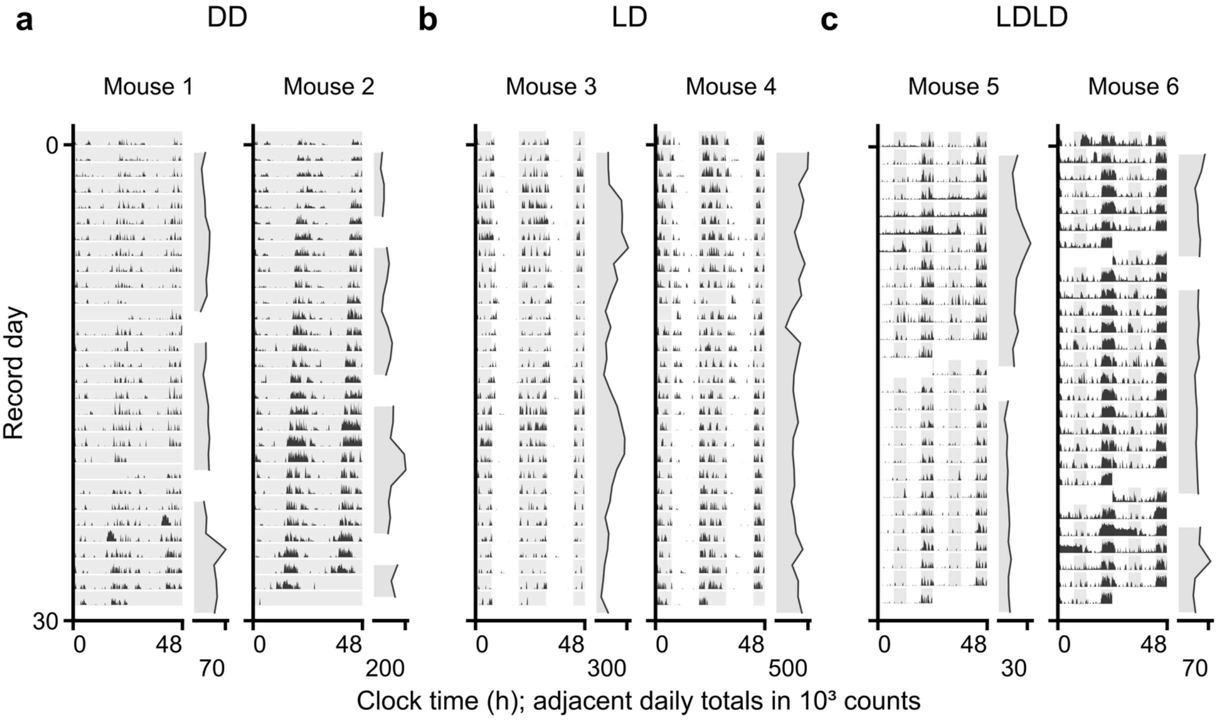


**Supplementary Figure 14. Representative activity recordings under DD, LD, and LDLD.** Double-plotted actograms show 30 days of activity in 10-min bins from two mice per condition, with adjacent complete-day activity totals. Gray shading indicates darkness; gaps in daily totals are due to excluded cage change day. Flagged DD bins were masked for display only and were not excluded from the underlying analysis. Examples are illustrative rather than individual model fits. Corresponding long-period spectra are shown in Fig. 3d to f.
